# Genomic relatedness and phenotypic similarity of *Escherichia coli* strains co-occurring in human gut microbiome samples

**DOI:** 10.64898/2026.12.16.774549

**Authors:** Mathilde Boumasmoud, Eva Rigendinger, Alex R. Hall

## Abstract

Distinct strains of the same species can coexist within an individual’s gut microbiome, yet the ecological basis for coexistence of closely related lineages remains unclear. Here, we hypothesized average genomic and phenotypic similarity would differ for sets of *Escherichia coli* strains from the same versus different individuals’ gut microbiomes, with the direction of any difference informing our understanding of which ecological processes determine within-individual-microbiome strain diversity. To test this, we sampled *E. coli* diversity in stool from ten healthy individuals by fingerprinting 100 chromogenically selected colonies per sample using REP-PCR, detecting co-occurring strains (multiple strains in a single sample) in 40% of samples. Co-occurring strains tended to be genomically more closely related than we would expect by chance, but this signal reflected their enrichment within phylogroups A and B1, rather than greater similarity at finer genomic scales. Co-occurring strain pairs had more similar metabolic profiles than random pairs across 95 single-carbon-source environments, primarily because of similar average biomass production across substrates, rather than which carbon sources they could use. We detected inhibitory interactions between some strain pairs, but found no evidence of reduced reciprocal inhibition among co-occurring strains. Finally, although accessory-genome composition showed no consistent association with co-occurrence, one co-occurring pair uniquely shared an antagonism-related genomic island. Overall, the genomic and phenotypic similarities observed among co-occurring *E. coli* strains are more consistent with habitat filtering by shared environmental constraints than with reduced intraspecific competition as a driver of strain co-occurrence in gut microbiome samples.

## Introduction

Hundreds of microbial species coexist in the human gut microbiome, and understanding the ecological processes that sustain such diversity is a key goal of microbial community ecology. For some taxa, this diversity also extends within species, with individual hosts harboring multiple conspecific strains that reflect separate colonization events [1]. Such intraspecific diversity raises the question of what permits or constrains the coexistence of closely related lineages within individual microbiomes [2]. Coexistence could be constrained by dispersal limitation or stochastic processes, in which case the *in situ* phenotypes of conspecific strains would not strongly influence their probability of coexistence. Alternatively, deterministic interactions driven by phenotypes expressed in local conditions may underlie coexistence. For example, intraspecific competition may constrain the coexistence of strains with similar ecological requirements, such that strains would need to be sufficiently differentiated in traits like nutrient use to avoid excluding one another, a form of niche partitioning [3]. Conversely, coexistence may be less contingent on intraspecific competition and more on which strains are suited to local conditions in an individual microbiome, in other words, habitat filtering [4,5]. Under this scenario, strains with relatively similar phenotypes would be more likely to coexist. If phenotypic similarity correlates with genomic relatedness [6,7], these contrasting scenarios may lead to opposite patterns in terms of average genomic similarity among strains from the same versus different microbiomes. Here, we hypothesized that strains co-occurring within the same gut microbiome would differ in their average genomic and phenotypic similarity from strains found in different individual microbiomes. The direction of any such difference and which phenotypes are involved could provide insight into the ecological processes that maintain intraspecific diversity within individual gut microbiomes.

We adress this question focusing on the key gut commensal *Escherichia coli*, a species for which culture-based studies have long suggested that individual hosts can harbor one to a few contemporaneous strains, in contrast to many other gut species in which within-host strain coexistence is less common [1]. Within individual hosts, *E. coli* diversity can include persistent resident lineages and shorter-lived transient ones [8–11] and a substantial body of work suggests that the establishment, persistence and turnover of particular clones are not purely stochastic [12]. Experimental studies have shown that differences in nutrient use can influence *E. coli* colonization and competitive outcomes in the gut [13–15]. Recent work has also revealed differences among *E. coli* phylogroups, broad genetic lineages within the species, in their relative abundance within hosts [16,17], spatial distribution along the gut [18], and colonization and residence strategies, with longer residence associated with pathogenicity and virulence-associated gene content [19]. Host-specific environmental constraints may also contribute to these dynamics, as suggested by a 20-year study of a single host [20]. Together, these studies indicate that lineage-associated traits, alongside local environmental context, contribute to *E. coli* establishment and persistence, but leave unresolved which strain-level traits and interactions determine whether particular strains coexist within the same microbiome.

Recent work has begun to examine strain coexistence more directly within human-associated microbial communities. Community-coalescence experiments have shown that conspecific strains can experience strong, context-dependent selection within complex gut communities [21], while work focusing on the skin microbiome has demonstrated that direct antagonism can restrict which strains co-occur within hosts [22]. A role for antagonistic interactions is also plausible for *E. coli*, where strains can directly inhibit one another through bacteriocins and phage-mediated antagonism for example. Importantly, many loci underlying these interactions are part of the accessory genome, as are other traits that may influence adaptation to the gut environment, including virulence genes involved in adhesion, capsule production, and iron acquisition. Accessory-genome composition may therefore capture ecologically relevant variation involved in both strain-strain interactions and adaptation to the gut environment. Because many accessory loci are mobile, horizontal gene transfer among strains occupying the same environment may further redistribute ecologically relevant traits independently of shared ancestry [23,24]. We therefore asked whether strains that co-occur within the same microbiome differ systematically from strains found in different microbiomes in their core genome relatedness and nutrient-use phenotypes, as well as in antagonistic interactions and accessory-genome composition. To do so, we first sampled *E. coli* strain diversity in stool from ten healthy individuals by fingerprinting 100 chromogenically selected colonies per sample, exceeding the typical depth of approximatively 10 colonies in many colony-based studies [20]. We then compared the average pairwise similarity between strains co-occuring in the same sample (the microbiome sample from one individual), hereafter referred to as sympatric pairs, and strains originating from different samples, hereafter referred to as allopatric pairs, at genomic and phenotypic levels.

## Materials and methods

### Microbiome samples and strain isolation

Stool samples were collected at the Department of Environmental Systems Science in Spring 2022 from anonymous healthy adult donors, who were not obese, not recovering from surgery, had not taken antibiotics in the previous six months, and had not tested positive for SARS-CoV-2 within two months. The sampling protocol was approved by the ETH Zurich Ethics Commission (EK 2020-N-150). Samples were processed anaerobically as described in [25]. Samples M2-M7 in that study are included in the present work together with four additional samples (M8, M10, M11, and M13). We plated the samples at several dilutions on Müller-Hinton chromogenic agar (Liofilchem), on which *E. coli* forms purple colonies. To minimize selection bias we selected 100 colonies from plates containing 100-150 purple colonies. We restreaked them on MacConkey agar (Sigma-Aldrich) to ensure pure isolates and counterselect *Enterococcus*. To estimate *E. coli* strain diversity, we screened all isolates with repetitive element palindromic PCR (REP-PCR, Supp. Method 1, Fig. S1). Isolates from the same sample with visually distinct banding profiles were considered putatively distinct strains, i.e., lineages whose genomic divergence is consistent with independent acquisition events rather than within-host diversification. Representative isolates of the dominant banding profile from samples M2-M7 (S2, S3, S4, S5, S6-1, and S7-1) had already been isolated and sequenced [25]. We selected one representative isolate per remaining putatively distinct strain, yielding fourteen isolates, of which ten were identified as *E. coli* (Supp. Method 2, Fig. S2).

### Genome analyses

We sequenced the ten newly selected *E. coli* isolates (S6-2, S7-2, S8, S10-1, S10-2, S11-2, S11-3, S11-4, S11-5 and S13; Supp. Method 3) and assembled the genome of all sixteen *E. coli* strains (Supp. Method 4). We annotated the assemblies with Bakta v1.12.0 [26], constructed a pangenome with Panaroo v1.7.90 [27], and inferred the phylogeny from with FastTree v2.1.11 [28] from the MAFFT v7.526 [29] core genome alignment. We determined phylogroup and multi-locus-sequence type with Clermontyping [30] and mlst [31] (Table S1). We calculated pairwise average nucleotide identity (ANI) with pyANI v0.3.0-alpha [32], using the NUCmer-based ANIm method [33]. These analyses supported our initial assignment of co-occurring isolates to distinct strains: isolates from the same sample belonged to different multilocus sequence types (Table S1) and even the most closely related pairs in our collection occurred across rather than within samples (S3/S7-1 followed by S7-2/S8 and S2/S10-2), with ANI values of 99.8%-99.6%, corresponding to genomic divergence on the order of 10’000 nucleotide positions.

We screened the genome assemblies for prophages, bacteriocins, and virulence-associated genes (Supp. Method 5, Tables S2-S4). To investigate shared accessory gene content among strains, we performed (i) an all-versus-all BLASTn comparison of the 64 plasmid sequences (Supp. Method 6, Table S5); (ii) calculated pairwise Jaccard distances from the Panaroo gene presence-absence matrix; and (iii) identified pair-specific genes (present in both strains of a given pair but absent from all others) and grouped them into genomic regions (Supp. Method 7, Table S6).

### Metabolic profiling

We measured growth of each strain on 95 individual carbon sources using Biolog AN microplates (Endotell AG, Switzerland). We diluted overnight LB cultures 1:1000 in the manufacturer’s inoculation fluid (AN-IF) and dispensed 100 µL per well. We incubated the microplates aerobically in a humidified box at 37 °C for 24 h with shaking, and measured endpoint optical density at 600 nm with a plate reader (Tecan NanoQuant Infinite M200 Pro). We performed three replicate blocks on different days, each started from independent colonies, including all sixteen strains in each block. We considered a substrate usable by a given strain if the mean blank-corrected OD_600_ minus its standard error exceeded 0.1 (Fig. S4). We derived two strain-level metabolic traits: mean biomass (mean blank-corrected OD_600_ across usable substrates) and niche breadth (number of usable substrates).

### Agar inhibition assays

To test reciprocal inhibition among the sixteen strains (256 directional interactions), we performed two agar inhibition assays, using (i) stationary-phase cultures and sterile-filtered supernatants and (ii) sterile-filtered supernatants from exponential-phase cultures grown without or with mitomycin C (Sigma Aldrich). We prepared the lawns by mixing 200 μl of exponential-phase cultures (grown for 1 h 45 after a 1:100 dilution from an overnight culture) with 6mL soft LB agar (0.4% w/v agarose, Sigma Aldrich) and spreading the mixture on LB agar plates. We then spotted 5 μl of each culture or supernatant. Exponential-phase supernatants were collected 5 h after a 1:100 dilution of overnight cultures, with mitomycin C (0.5 µg/mL) added after 1 h where applicable [18]. We performed each assay three times on different days, with cultures or supernatants from all strains and conditions spotted on the same lawns. We considered interactions inhibitory if clearing or increased lawn transparency occured in at least two of the three replicates. We further assessed the stability and dilution-dependent activity of selected inhibitory supernatants (Supp. Method 8).

### Statistical analyses

We conducted all statistical analyses in R v4.6.1. To assess whether metabolic similarity between strains was associated with their genetic relatedness, we performed Mantel tests using the mantel function from vegan v2.7-1, with Spearman rank correlation between pairwise genome-wide genetic distances (defined as 100 − genome-wide ANI) and Euclidean metabolic distances. To test for associations between strain co-occurrence and genomic or phenotypic characteristics, we performed a series of permutation tests. Depending on the hypothesis tested, we randomly reassigned clade, phylogroup, sample, or sympatric/allopatric labels without replacement using the sample() function. All tests included 9’999 permutations. We calculated one-sided p values with a +1 correction: p = (n_extreme + 1)/(9’999 + 1), where n_extreme is the number of permuted statistics at least as extreme as the observed statistic in the prespecified direction [34]. The prespecified directions were: a higher fraction of sympatric pairs in which both strains belonged to the A-B1 clade or shared the same phylogroup than expected under random label assignment; higher ANI, lower Euclidean or Jaccard metabolic distances, and lower interaction-profile distances among sympatric relative to allopatric pairs; a lower proportion of inhibitory interactions among sympatric relative to allopatric pairs; a higher proportion of strain pairs sharing at least one pair-specific accessory-gene cluster among sympatric relative to allopatric pairs. Further details of individual tests are provided in the Supp. Method 9.

## Results

### In a subset of microbiome samples, multiple *E. coli* strains co-occur

We assessed *E. coli* strain richness in microbiome samples of ten healthy individuals by plating resuspended stool and isolating 100 colonies putatively identified as *E*.*coli* on chromogenic agar. To distinguish strains, which we operationally define as distinct lineages consistent with independent acquisition events rather than within-host diversification of a single lineage, we applied REP-PCR fingerprinting (see Materials and Methods). In four samples (M6, M8, M11, and M13), a subset of isolates were not *E. coli*, but instead identified as *Klebsiella michiganensis, Citrobacter braakii*, or *Hafnia alvei*. Generally this affected no more than two colonies, except in M11 where 56 colonies were affected (Fig. S2A). We detected multiple co-occurring *E. coli* strains in 40% of the microbiome samples and a single strain in the remaining 60% (Fig. 1). In most of the samples with multiple strains, one strain was dominant and the other was rare (M6, M7 and M10). One sample was an exception in that we detected two codominant strains together with two rarer strains (M11). Because several previous studies have relied on shallower colony sampling to evaluate *E*.*coli* strain richness, we used downsampling to quantify the effect of sampling depth on estimated *E. coli* strain richness (taking random subsets of the colonies from each sample, varying the number of colonies per sample; Fig. S2B). This showed that recovery of multiple strains was much less likely with fewer colonies per sample. For example, in M6, M7, and M10, more than one strain was detected in only 5% to 14% of simulations (depending on the sample) if we took five colonies per sample. In contrast, in M11, the two codominant strains were both recovered in 96% of simulations with five colonies per sample, but then we recovered all four strains from this sample in in only 0.7% of simulations. In summary, multiple *E. coli* strains co-occur in a subset of microbiome samples, and their often highly unbalanced relative abundances highlight the value of relatively deep colony sampling for detecting multiple-strain colonization.

**Fig. 1.**
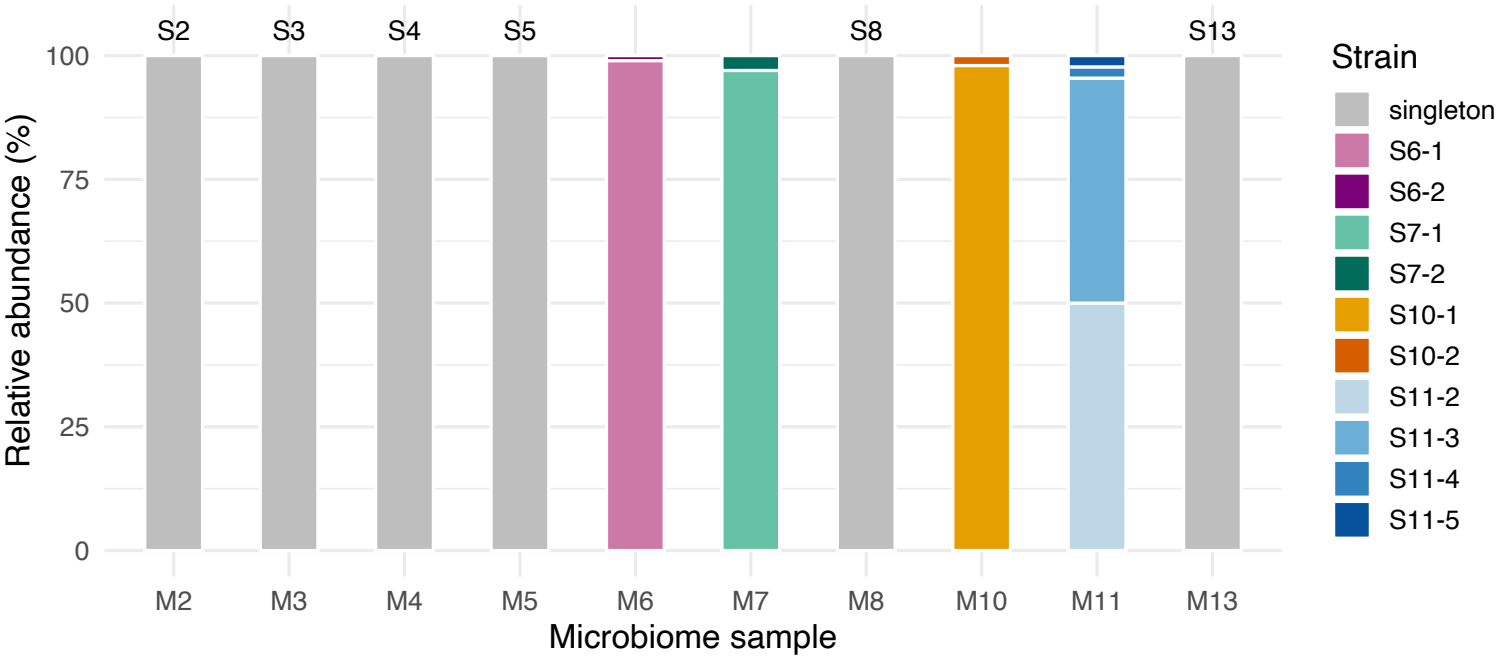
*E. coli* strain richness and relative abundance across microbiome samples. Each stackbar shows the relative abundance in percentage of all *E. coli* strains detected in a given microbiome sample, across ten samples in total (M2-M8, M10, M11, M13). Strains detected as the only *E. coli* strain in a sample are grouped in the legend as *singleton* and shown in grey, with the strain label indicated above the corresponding bar using matching numbering (e.g. strain 2, S2, is the only strain detected in microbiome sample 2, M2). Strains co-occurring within the same sample are shown in sample-specific color palettes and distinguished by dash-number labels (e.g., the strains co-occurring in microbiome sample M6 are labeled S6-1 and S6-2). Absolute colony counts and the number of colonies assigned to other species in each sample are shown in Fig. S2.

### Co-occurring strains are enriched within the A-B1 clade but do not cluster at fine genomic scales

To determine whether genomic relatedness of strains co-occurring within the same microbiome sample differed from typical relatedness among strains isolated from independent stool samples, we examined the core genome phylogeny of all sixteen strains. From multi-strain samples, most strains belonged to phylogroups A and B1 and therefore clustered within the same clade, hereafter referred to as the A-B1 clade. Consistent with this, the observed number of sympatric pairs in the A-B1 clade was higher than we would expect under a null model in which clade labels were randomly reassigned among strains (7 of 9 sympatric pairs involved two A-B1 strains; one-sided permutation test, p = 0.029; Fig. 2B; see also Fig S3A). Conversely, 5/6 singletons belonged to the B2-F clade. This two-clade population structure was reflected in the bimodal distribution of pairwise comparisons of average nucleotide identity (ANI) among strains. Higher ANI values (>98%) corresponded to comparisons within the A-B1 clade or within phylogroup B2, whereas lower ANI values (<98%) corresponded to comparisons across these groups or involving the phylogroup F strain S13 (Fig. 2C). Sympatric pairs showed a non-significant trend toward higher genomic relatedness than allopatric pairs (mean ANI difference =0.5653 percentage points; one-sided permutation test, p = 0.054; Fig. 2D). However, this was driven by the concentration of sympatric pairs within the A-B1 clade, rather than by elevated relatedness at finer genomic scales. Supporting this interpretation, sympatric pairs were not more frequently from the same phylogroup than we would expect based on a null model in which phylogroup labels were randomly shuffled among strains (2 of 9 sympatric comparisons, one-sided permutation test, p = 0.713; Fig. S3B). Likewise, when comparisons were restricted to the A-B1 clade, sympatric pairs were not more closely related than allopatric pairs (mean ANI difference = −0.0042 percentage points; one-sided permutation test, p = 0.476; Fig. S3C,D). In conclusion, co-occurring strains clustered within the A-B1 clade, but not at finer genomic scales.

**Fig. 2.**
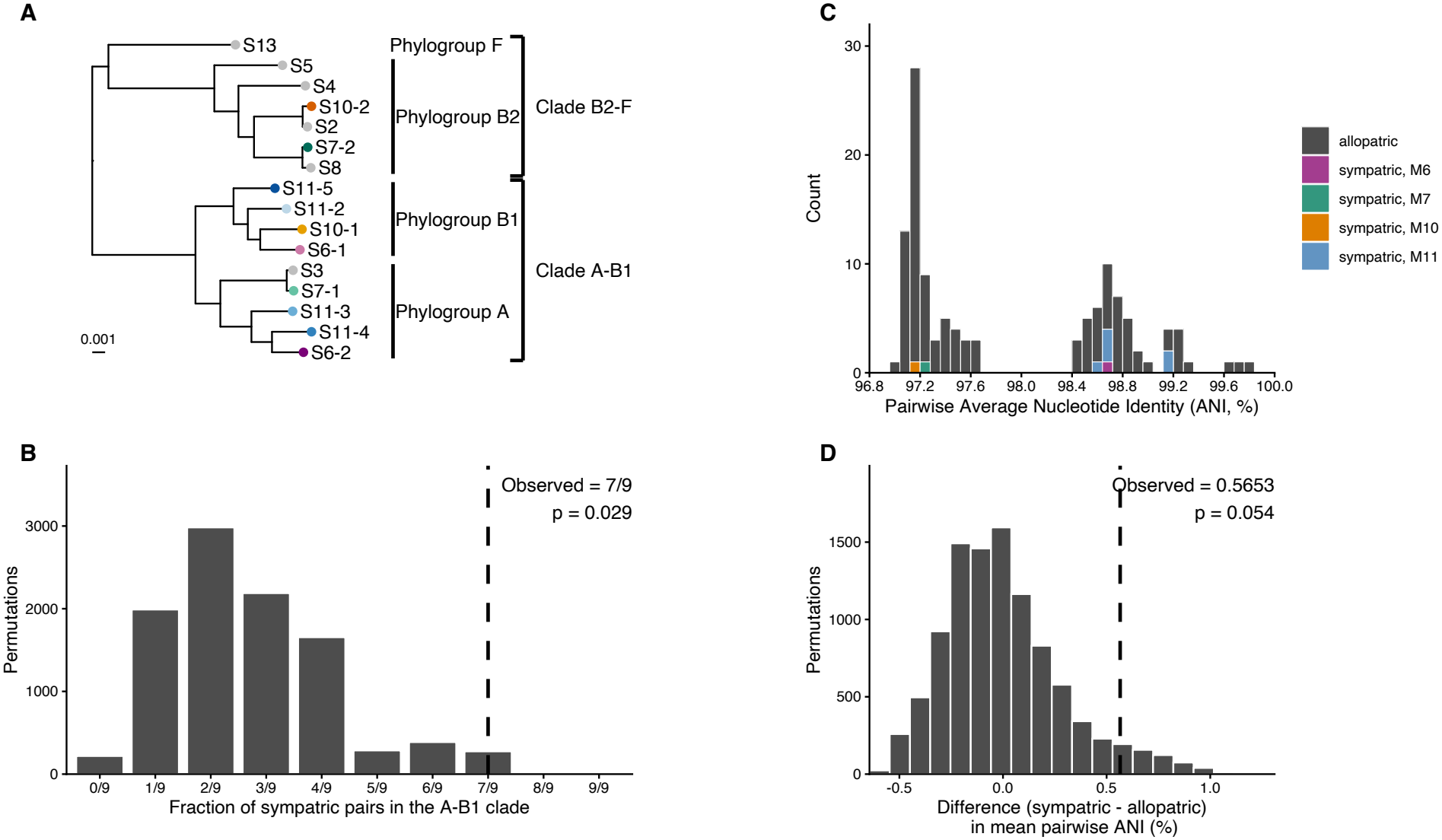
Genomic relatedeness of co-occuring strains. **A** Midpoint-rooted maximum-likelihood phylogeny of the sixteen *E. coli* strains based on core gene alignment (of length 2.8 Mb, so scale-bar corresponds to ∼2’800 substitutions). Tip colours correspond to strain labels used in Fig. 1, with singletons in gray and co-occuring strains highlighted in sample-specific color palettes. Phylogroup assignments are indicated on the right. **B** One-sided permutation test assessing whether sympatric strain pairs are enriched within the A-B1 clade. Under the null model, A-B1 and B2-F clade labels were randomly reassigned among strains while preserving strain identity, sample membership and sympatric/allopatric classification. For each permutation, the fraction of sympatric pairs in which both strains belonged to the A-B1 clade was recalculated. The histogram shows the null distribution and the observed fraction (from the unpermuted dataset) is indicated with a dashed line. **C** Distribution of pairwise average nucleotide identity (ANI) values among all strain pairs. Allopatric comparisons, defined as pairs of strains isolated from different microbiome samples, are shown in gray. Sympatric comparisons, defined as pairs of strains co-occurring within the same microbiome sample, are colored according to the corresponding sample (M6, M7, M10, and M11; see legend on the right). **D** One-sided permutation test assessing whether, across all strains, sympatric strain pairs have higher mean ANI than allopatric pairs. Under the null model, strains were randomly reassigned to microbiome samples while preserving the observed number of strains per sample and pairwise ANI values. In each permutation, sympatric/allopatric status was then reassessed for each pair and the mean ANI among sympatric pairs minus the mean ANI among allopatric pairs was calculated. The histogram shows the null distribution and the dashed line indicates the observed value (from the unpermuted dataset). Positive values indicate higher mean ANI among sympatric than allopatric pairs.

### Co-occurring strains have similar metabolic profiles

We next asked whether strain co-occurrence was associated with similarity in strain-level ecological phenotypes. We focused first on growth across a panel of 95 carbon sources (Fig. 3A), comparing pairwise distances between co-occurring strains and strain pairs from different samples (Fig. 3B). Co-occurring strains had more similar growth profiles across carbon sources than allopatric pairs, as reflected by lower Euclidean metabolic distances (observed difference = −0.4483, p < 0.001; Fig. 3C). Because this distance measure is sensitive to both how well each strain grows on average and how their growth varies across carbon sources, we made a second analysis but with an alternative distance measure (Jaccard), accounting only for which carbon sources support viable growth of each strain (i.e., a binary measure of growth across all substrates for each strain). By this measure, there was no significant tendency for sympatric pairs to be more similar than allopatric pairs (observed difference = −0.06, p = 0.087). This suggests the overall similarity of co-occurring strains reflects how well they grow across the different carbon sources, not only which carbon sources they can use. Similarly, there was no average sympatric vs allopatric difference in niche breadth, defined here as the number of carbon sources usable by a given strain (observed difference = −1.2192, p = 0.377; Fig. 3E and Fig. S5C,D). Despite this, the overall higher similarity between co-occurring pairs observed above (Fig. 3C) was not explained only by similarities in terms of average growth across usable substrates: similarity of average growth was not significantly different for sympatric vs allopatric pairs (observed difference = −0.0313, p = 0.066; Fig. 3D and Fig. S5A,B). Thus, overall metabolic similarity reflected both how well each strain grew and how this varied between substrates.

**Fig. 3.**
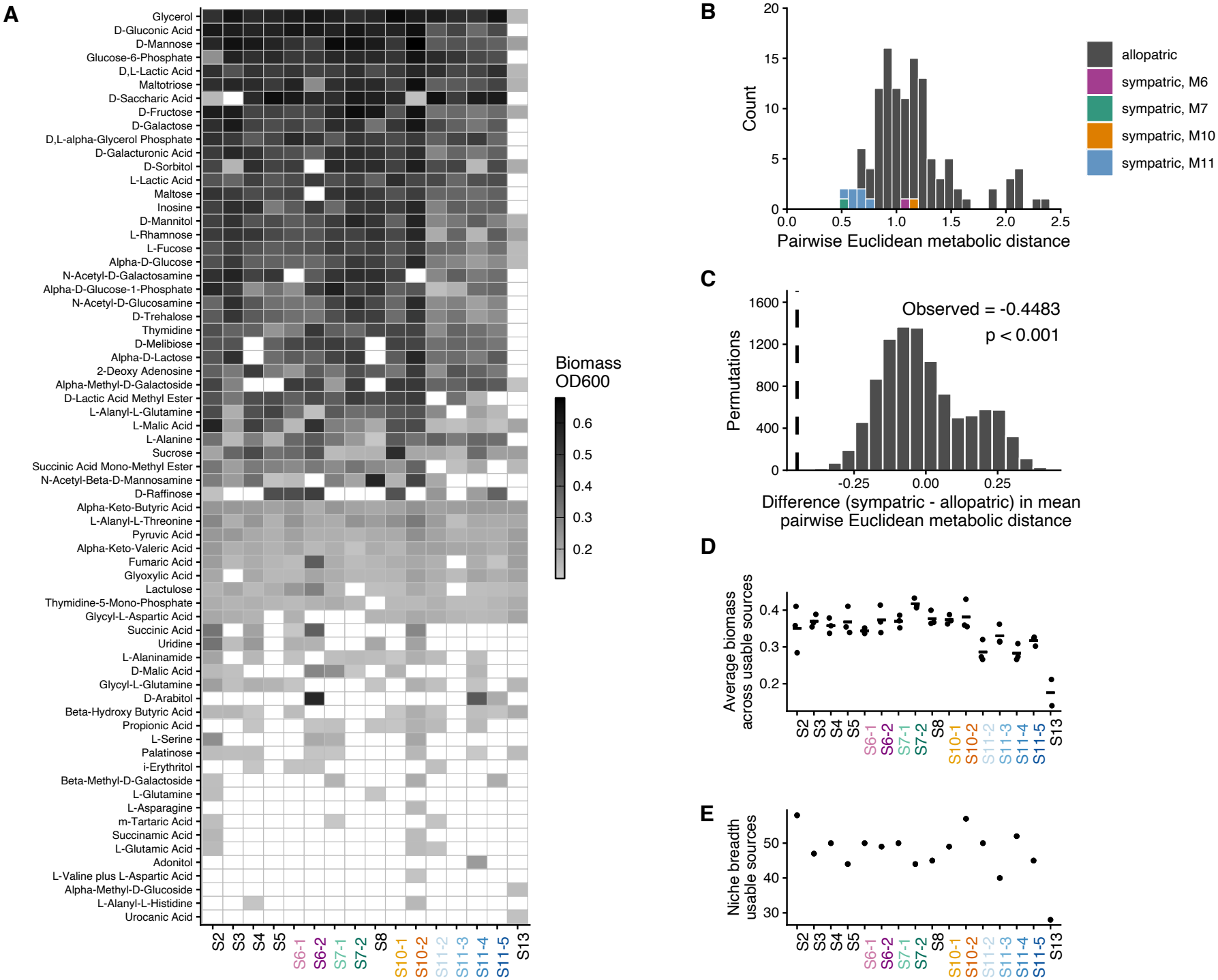
Metabolic similarity of co-occurring strains. **A** Quantitative growth profiles of the 16 *E. coli* strains across the 67 (out of 95 tested) carbon sources usable by at least one strain. Tile color indicates mean biomass production after 24 h of aerobic incubation, measured as calibrated OD600. White tiles indicate carbon sources classified as not usable for a given strain, defined as those for which mean calibrated OD600 minus one standard error did not exceed 0.1 (see Materials and Methods and Fig. S4). Carbon sources are ordered by decreasing mean biomass production across strains, while strains are shown in the same order and color scheme as in Fig. 1. **B** Distribution of pairwise Euclidean distances calculated from quantitative growth profiles. Allopatric comparisons, defined as pairs of strains isolated from different microbiome samples, are shown in gray. Sympatric comparisons, defined as pairs of strains co-occurring within the same microbiome sample, are colored according to the corresponding sample (M6, M7, M10, M11; see legend on the right). **C** One-sided permutation test assessing whether sympatric strain pairs have lower Euclidean metabolic distances than allopatric strain pairs. Sample labels were randomly reassigned among strains while preserving the observed number of strains per sample, and sympatric/allopatric status was reassessed for each pair. For each permutation, the mean Euclidean distance among sympatric pairs minus the mean Euclidean distance among allopatric pairs was calculated. The histogram shows the null distribution and the dashed line indicates the observed difference in mean distance. Negative values indicate that mean Euclidean distance was lower among sympatric pairs than among allopatric pairs. **D** Average biomass production across usable carbon sources for each strain. Individual replicates are shown with dots and the mean is shown with a horizontal bar. **E** Niche breadth for each strain, defined as the number of carbon sources classified as usable.

We next asked whether the metabolic similarity signal was driven disproportionately by particular samples or strains. Because M11 contributed the largest number of sympatric comparisons and its strains had relatively low average biomass production, we repeated the Euclidean-distance analysis after excluding all strains from M11 (S11-2, S11-3, S11-4, S11-5). The trend remained negative but was no longer statistically significant (observed difference = −0.2743, p = 0.102), indicating that M11 contributed substantially to the overall signal. We also tested whether the signal was sensitive to strain S13, the most extreme outlier in terms of average biomass production, which contributed only to allopatric comparisons. When excluding S13, sympatric pairs remained significantly more similar than allopatric pairs in terms of Euclidean distance (observed difference = −0.3278, p < 0.001) whereas Jaccard distances remained non-significant (−0.0142, p = 0.235), consistent with the full-dataset analysis.

Finally, we evaluated whether the metabolic similarity signal was linked with the underlying genetic population structure. Because sympatric pairs were enriched within the A-B1 clade, one possibility is that their lower metabolic distances simply reflect an underlying association between relatedness and phenotypic similarity, rather than an association with co-occurrence itself. Consistent with such an underlying association, genome-wide genetic distance, defined as 100 − genome-wide ANI, was positively correlated with Euclidean metabolic distance (Mantel Spearman ρ= 0.234, p = 0.001; Fig. S6C). To account for this, we repeated the Euclidean-distance analysis after restricting the dataset to pairwise comparisons in which both strains belonged to the A-B1 clade. Within this clade-restricted set, sympatric pairs remained significantly more similar than allopatric pairs (observed difference = −0.319, p = 0.006; Fig. S6A,B). Similarly, using an alternative approach to account for relatedness, by retaining all pairwise comparisons but permuting sympatric/allopatric labels only within two genetic-distance bins (<2% or >2% ANI), sympatric pairs remained significantly more metabolically similar than allopatric pairs (observed difference = −0.4483, p < 0.001; Fig. S6D). In summary, co-occurring strains had more similar quantitative growth profiles than random pairs. Although this signal was strongly influenced by sample M11, it persisted in direction across sensitivity analyses, and was not fully explained by genome-wide similarity.

### Antagonistic interactions are not linked to co-occurrence

We next tested whether co-occurring strain pairs differed from non-co-occurring pairs in direct inhibitory interactions, another phenotype that could potentially influence within-host coexistence. For example, if direct inhibitory interactions preclude co-occurrence (because they can lead to one strain excluding others), then such interactions may be relatively rare between co-occurring strains. In agar-lawn assays (Figs. S7), spotting live stationary-phase cultures of each strain onto lawns of every other strain revealed inhibitory interactions in 43/256 combinations (Fig. 4A). However, these inhibitory interactions were not depleted among co-occurring pairs (observed difference in proportion of inhibitory interactions sympatric – allopatric: −0.147, p = 0.300, Fig. S9). The strongest pattern was one of directional, strain-specific inhibition: strains that inhibited multiple lawns (S3, S5, S7-1, S7-2 and S10-2) were themselves rarely or never inhibited, while strains that were inhibited by several others (S2, S4, S6-1, S6-2, S8, S10-1, S11-2, S11-3, S11-4, S11-5) rarely or never inhibited other strains. Several sympatric strain sets shared the same overall interaction tendency. For example, strains from samples M6 and M11 were generally susceptible to inhibition, whereas strains from sample M7 were generally inhibitory. Consequently, sympatric strain pairs tended to resemble one another in how they interacted with the full strain panel, with lower susceptibility-profile distances than allopatric pairs (normalized Hamming distance; observed difference = −0.0989, p = 0.023), and a non-significant tendency for lower inhibition-profile distances (normalized Hamming distance; observed difference = −0.172, p = 0.099). Cell-free supernatants from these same cultures produced only a single detectable inhibitory interaction (Fig. S8), suggesting most inhibition observed with live cultures either depends on contemporaneous growth or inhibitory factors that were present at insufficient concentrations in supernatants. We therefore treated exponential-phase cultures with mitomycin C, an SOS-inducing agent commonly used to stimulate colicin production and prophage induction [35,36]. Cell-free supernatants from mitomycin C-induced cultures revealed inhibition in 32/256 combinations, including 11 that were also detected with live cultures, and 21 that were specific to this treatment. The only interaction detected under all assay conditions (that of S6-1 by S11-2) was associated with plaque formation (Fig. S10), suggesting phage-mediated inhibition in this pair. In summary, during reciprocal exposure to each others’ supernatants, sympatric pairs did not show more similar interaction profiles than allopatric pairs and inhibitory interactions were also not depleted among co-occurring strains, indicating that antagonistic interactions are not linked to co-occurrence across assay conditions.

**Fig. 4.**
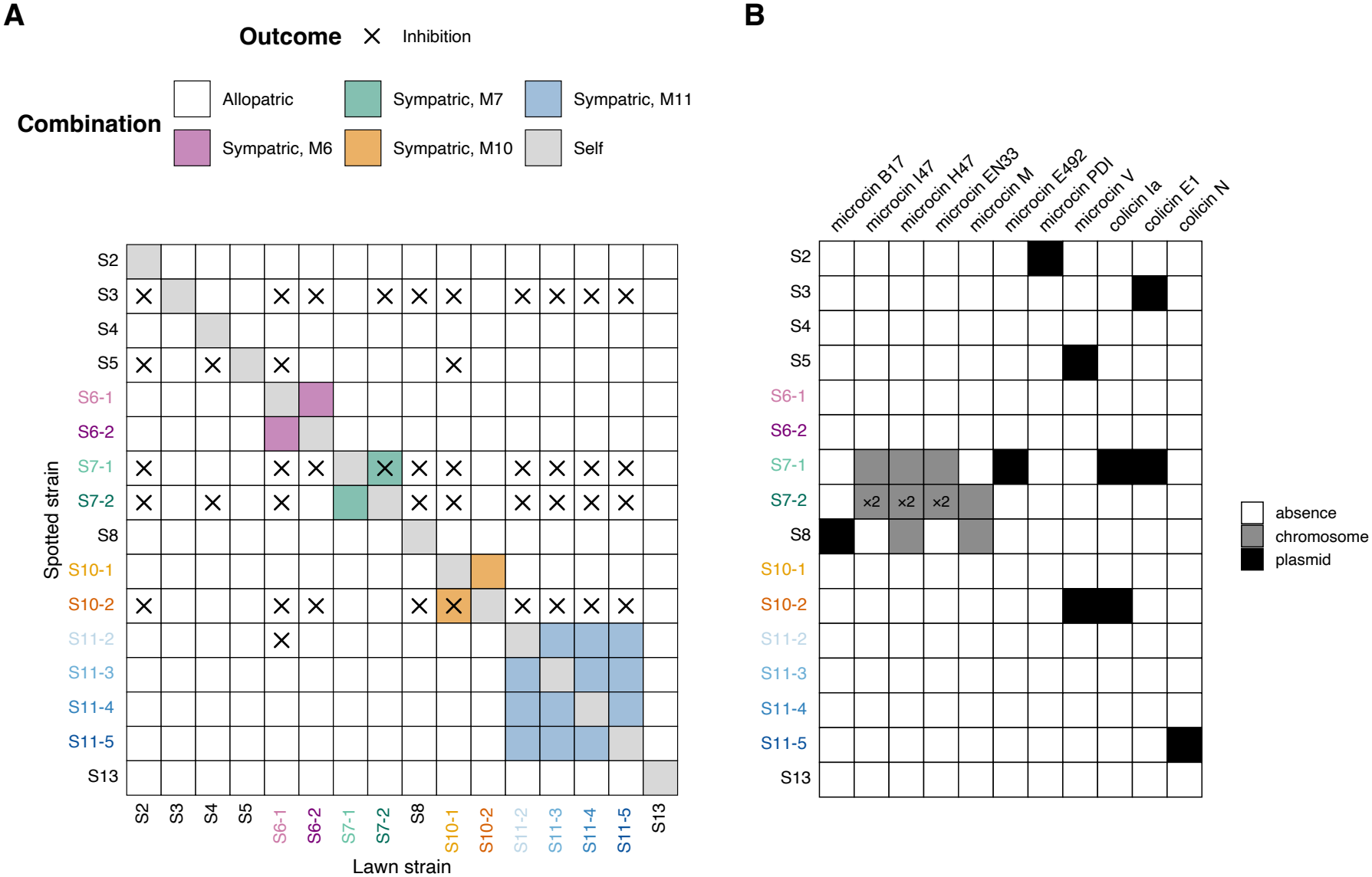
Reciprocal inhibition and distribution of bacteriocin-encoding genes among strains. **A** Pairwise inhibition matrix for stationary-phase cultures spotted on agar lawns. Rows indicate spotted strains and columns indicate lawn strains. Pairs where inhibition was detected are marked ‘×’; sympatric combinations are colored according to sample identity, and self-comparisons in light gray (see legend). Strains are shown in the same order and color scheme as in Fig. 1. **B** Distribution and genomic location of predicted bacteriocin genes across the sixteen strains genome. Columns indicate individual putative bacteriocin-encoding genes, and rows indicate strains. Black tiles indicate plasmid-encoded bacteriocins, grey tiles indicate chromosomally encoded bacteriocins, and white tiles indicate that no corresponding gene was detected or that only a partial gene sequence was identified (as for colicin Ia in strain S5; Table S3). The notation ×2 indicates the presence of homologous genes at two distinct loci within the same strain (see Fig. S16 and Table S4).

To assess whether these strain-specific inhibitory phenotypes were associated with known genetic determinants of antagonism, we examined the distribution of putative prophage- and bacteriocin-loci across strains. Every strain encoded at least one, and often several, complete or high-quality putative prophages (Table S2), whereas putative bacteriocins, including microcins and colicins, were less broadly distributed across strains (Fig. 4B, Fig. S11). Most bacteriocins were encoded on plasmids, except for microcins I47, H47, EN33 and M. No co-occurring pair carried the same plasmid-encoded bacteriocin (Fig. 4B). Bacteriocin profiles were broadly consistent with the inhibitory interactions observed above: all strains with broad inhibitory phenotypes in at least one condition (S3, S5, S7-1, S7-2, S10-2, S11-2 and S11-5, Fig. 4A, Fig. S8) encoded one or more bacteriocins, with the exception of the plaque-forming strain S11-2 (Fig. 4B). Conversely, most strains that were generally susceptible to inhibition across conditions lacked well-characterized bacteriocin loci. Thus, the distribution of well-characterized antagonism-related loci was broadly consistent with strain-specific inhibitory phenotypes.

### Limited evidence of accessory-genome sharing within microbiome samples

We next asked whether co-occurring strains showed greater accessory-genome similarity or mobile genetic element sharing, as might result from shared selective pressures or within-host exchange. Accessory-genome distance, measured as Jaccard distance based on accessory-gene presence/absence, was strongly associated with core-genome distance (Spearman’s ρ = 0.81, p < 0.001, Fig. S12AB) but did not differ significantly between sympatric and allopatric strain pairs (observed difference in mean Jaccard distance: −0.0252; p = 0.216, Fig. S12CD). We reasoned that, even in the absence of greater overall accessory-genome similarity, sharing of mobile genetic elements might be more common among co-occurring than allopatric strain pairs. We first examined plasmids and identified five sets of nearly identical plasmids, each shared by two to five strains, but none involving co-occurring strains (Fig. S12, Table S5). One was a putatively conjugative plasmid of >80 kb shared by S7-1 and S10-2, which encoded colicin Ia in S7-1. Colicin Ia was absent in the homologous plasmid in S10-2, which carried colicin Ia and microcin V on a different plasmid instead (Fig. S13). The remaining four sets consisted of small plasmids (<10 kb) without obvious phenotype-relevant accessory genes (Fig. S13, Table S5).

Because accessory genes can also occur as chromosomal cargo, we next examined all pair-specific accessory-gene clusters. We defined these as genomic regions containing at least three accessory genes that were present in both strains of a given pair and absent from all other strains in the dataset. We then asked whether such clusters were enriched among co-occurring strains. Four of nine sympatric pairs shared at least one pair-specific cluster, compared with 42 of 111 allopatric pairs (44.4% versus 37.8%, respectively; Fig. S14A), but this difference was not greater than expected under permutation of strain-to-sample assignments (p= 0.472; Fig. S14B). Pair-specific gene clusters were more common among closely related strains (<2% nucleotide divergence): 51% shared at least one cluster, compared with 29% of more distantly related pairs (Fisher’s exact test, p = 0.012). Among strain pairs sharing at least one cluster, the number of shared clusters decreased with genetic distance (Spearman’s ρ =−0.51, p <0.001, Fig S14C). Among sympatric pairs, S11-2/S11-5 and S11-3/S11-4 shared four and three pair-specific clusters, respectively (Table S6), including potentially ecologically relevant loci, such as an 18-gene copper- and silver-resistance system [37]. Because both of these pairs were highly similar at the whole-genome level (99.2% ANI), sharing of these clusters may reflect common ancestry rather than horizontal transfer. While their presence could have contributed to the success of these strains within the shared host environment, they do not explain the metabolic phenotype shared by all four strains from this sample (Fig. 3). An additional analysis showed no clusters were uniquely shared by more than two strains within M11. S6-1 and S6-2 (98.6% ANI) shared one three-gene cluster (Table S6), whereas no pair-specific clusters were detected between S10-1 and S10-2. By contrast, S7-1 and S7-2 (97.2% ANI) shared a 13-gene cluster spanning approximately 50 kb of the chromosome (Table S6, Fig. S15).

The gene cluster shared by S7-1 and S7-2 was adjacent to a tRNA-Phe locus in both strains and included several antagonism-related determinants, including the microcin I47/H47 biosynthesis gene cluster [59], the recently characterized microcin EN33 [52,60], and a putative contact-dependent growth inhibition (CDI) system [61] (Fig. S15). Although the overall gene combination and genomic context were specific to this strain pair, several individual genes within this genomic island also had homologs in other strains. For example, microcin H47-associated genes were also present in S8. Within S7-2 itself, we identified two further chromosomal microcin loci, one containing I47/H47-related genes and the other EN33-related genes (Fig. 4C, Fig. S16A), resulting in an unusual total of three chromosomal microcin loci [38]. The microcin locus embedded within the S7-1/S7-2-specific island was substantially more closely related between the two strains than to any of the additional microcin loci in S7-2 or to that of S8 (Fig. S16B). Extended regions of the island shared >99.5% nucleotide identity between S7-1 and S7-2 (Fig. S15), markedly exceeding their 97.2% genome-wide ANI. This is consistent with a more recent shared evolutionary history of the island than of the surrounding genomes, potentially involving horizontal transfer. In summary, we found no overall signal that plasmid or accessory-gene sharing explains strain co-occurrence, although the antagonism-associated genomic island shared by S7-1 and S7-2 is consistent with the broad inhibitory phenotypes of both strains (Fig. 4A) and shows signs of relatively recent shared ancestry compared with the rest of their genomes.

## Discussion

Within-host *E. coli* strain diversity was relatively common but strongly uneven, typically comprising one dominant strain accompanied by a rarer strain. This level of strain diversity is comparable to that reported in previous studies [16,17], including some that screened substantially fewer colonies per sample [18–20]. The level of agreement between studies may be influenced by both the underlying strain diversity of the host populations studied, and colony-selection strategies. Downsampling of our dataset revealed that, all else being equal, screening 100 colonies rather than fewer than 10 can dramatically increase the likelihood of detecting rare strains. Co-occurring strains tended to be more genomically and phenotypically similar than strains from different hosts. The genomic trend reflected enrichment of co-occurring pairs within the A-B1 clade. Their phenotypic similarity was driven by similarities in the magnitude of growth acoss carbon sources, with little contribution from the range of substrates they could use. Co-occurring strains did not show reduced reciprocal inhibition. Consistent with this, they did not specifically share antagonism-related accessory genes, with one notable exception.

Our findings suggest that within-host strain diversity is not necessarily associated with signatures of niche partitioning or reduced antagonism, two mechanisms proposed to explain strain coexistence based on classical coexistence theory [39,40] and empirical observations in microbial communities [41,22]. Instead, our results are more consistent with habitat filtering, whereby local conditions within an individual microbiome favour strains with similar characteristics. This interpretation aligns with emerging evidence that strain coexistence is influenced by the surrounding microbiome. Experimental work with human stool-derived microbial communities has shown that interactions within the microbiome can attenuate fitness differences between conspecific strains and facilitate their coexistence [21], while a 20-year longitudinal study of *E. coli* strains from a single human host revealed enrichment of particular metabolic and phage-defense accessory genes across distinct strains sampled over time, suggesting selection imposed by the microbiome [20]. In our study, the strongest support for this habitat-filtering interpretation came from similarities in the magnitude of growth across carbon sources between co-occurring strains, raising the possibility that they share broader physiological characteristics, such as growth efficiency or stress tolerance, that favour their establishment under similar environmental conditions. Competition experiments under physiologically relevant nutrient conditions, ideally in the presence of the strains’ associated microbiomes, could help establish the contribution of shared environmental preferences to strain co-occurrence.

The non-random phylogenetic distribution of co-occurring strains also suggests a role for lineage-associated traits. Most co-occurring pairs belonged to the A-B1 clade, whereas singleton strains were more frequently associated with the B2-F clade. This pattern is consistent with previous studies reporting phylogroup-specific differences in within-host population structure and persistence, including reduced coexistence when B2 strains dominate [16] and variation in residence times among phylogroups [19]. For instance, the greater intestinal persistence of B2 strains has been associated with virulence-related traits, although their contribution is difficult to disentangle from phylogenetic background [20]. Recent genomic evidence also links bacteriocin carriage to virulence-related traits, particularly iron-acquisition systems [42]. Consistent with this, most bacteriocin-encoding strains in our dataset carried genes associated with adhesion, capsule production or iron acquisition (Fig. S11). Beyond these potential biological explanations, lineage-dependent differences in colonization and persistence may also influence the likelihood of strain co-detection at a given timepoint. Given our single-timepoint sampling, co-occurrence does not necessarily imply long-term coexistence. Longitudinal sampling would help distinguish persistent from transient strain associations and determine whether the patterns identified here extend to long-term coexistence.

Finally, we found little evidence that plasmid or accessory-gene sharing was enriched among co-occurring strains. One notable case was the antagonism-related region shared by S7-1 and S7-2, which could reflect horizontal gene transfer or selection within a shared environment. This region may contribute to the broad inhibitory activity of both strains, although both strains encode additional bacteriocins and our assay lacked the iron-limited conditions commonly used to assess microcin activity. S7-2 carried three distinct, partially homologuous microcin loci, a rarely documented feature [38]. Given the role of microcins in competition among Enterobacteriaceae [43,44], this unusual repertoire raises the question of whether carrying multiple loci could confer additional competitive advantages. More broadly, this example suggests that, alongside the general phylogenetic and phenotypic patterns identified here, the ecological mechanisms behind co-occurrence may vary among individual microbiomes.

In conclusion, the phylogenetic and quantitative growth similarities among co-occurring strains, together with the absence of a signature of reduced antagonism, point to the importance of lineage-associated characteristics and shared environmental preferences for within-host strain diversity.

## Funding

This work was supported by the Swiss National Science Foundation (SNSF project 320030-231258; A.R.H.).

## Data availability

The genome sequences of all sixteen E. coli strains are uploaded on ENA (European Nucleotide Archive) and accessible either through project PRJEB80311 (S2, S3, S4, S5, S6-1, and S7-1) or PRJEB129920 (S6-2, S7-2, S8, S10-1, S10-2, S11-2, S11-3, S11-4, S11-5, see Table S1 for accessions). All other data supporting the findings of this study will be available on Figshare (https://doi.org/10.6084/m9.figshare.35085445) upon publication.

## Notes

### Competing Interest Statement

The authors have declared no competing interest.

