## Supplementary Information for "Genomic relatedness and phenotypic similarity of *Escherichia coli* strains co-occurring in human gut microbiome samples"

*Corresponding author: mathilde.boumasmoud@env.ethz.ch

### Supplementary Methods

#### 1. REP-PCR

We used the primers REP1R (5′-NNNGCGCCGNCATCAGGC-3′) and REP2R (5′-ACGTCTTATCAGGCCTAC-3′) [1] with GoTaq Green Mastermix (Promega) and the following thermocycling conditions : 94 °C 4 min; 30 cycles of 94 °C 4 min, 40 °C 1 min, 65 °C 8 min; 65 °C, 16 min. We visualized products by gel electrophoresis at 75 V and 200 mA, for 60 min on 2% agarose gels (Fig. S1).

#### 2. Species identification

We confirmed species identity of fourteen new isolates with a *dnaJ* PCR using the primers DN1-1F (5′-GATYTRCGHTAYAACATGGA-3′) and DN1-2R (5′-TTCACRCCRTYDAAGAARC-3′) [2]. This assigned most of the isolates to *E. coli* (10/14) with the remaining isolates identified as *Klebsiella michiganensis* (1/14), *Citrobacter braakii* (1/14), or failing to amplify (2/14). We subsequently analyzed the two isolates that failed to amplify with MALDI-TOF mass spectrometry and identified them as *Hafnia alvei*.

#### 3. Whole-genome sequencing

Whole-genome sequencing was performed at the Institute of Medical Microbiology, University of Zurich (IMM, UZH). DNA was extracted with the Maxwell RSC Blood DNA Kit (Promega, Madison USA). Short-read libraries were prepared with the QIAseq FX DNA Library Kit (QIAGEN, Hilden, Germany) for 150 bp paired-end sequencing on an Illumina NextSeq1000. For long-read sequencing, DNA was further cleaned up using SPRI beads at a 1:1 bead-to-sample ratio. Libraries were prepared with the Rapid Barcoding Kit 24 V13 (Oxford Nanopore Technologies, Oxford, UK) and loaded on a Minion R.10.4 flowcell on a GridION (Oxford Nanopore Technologies, Oxford, UK).

#### 4. Genome assembly

We assembled genomes with Autocycler v0.6.2 [3], by subsampling the long reads into four and inputting each subsample to the assemblers Canu v2.3 [4], Flye v2.9.6 [5], Miniasm v0.3 [6] and Raven 1.8.3 [7]. The software environment also included Minipolish v0.2.1 [8], Minimap2 v2.30-r1287 [9], and Samtools v1.23 [10] as supporting tools. The assemblies of two strains, S7-1 and S6-2, initially failed complete resolution with this workflow, but were ultimately fully resolved after custom adjustments. For S6-2, which had relatively low long-read coverage, we repeated the assembly without read-subsampling. For S7-1, we repeated the assembly after retaining only the long reads which mapped to a short-read-only assembly generated with Unicycler v0.5.1 [11]. We polished all Autocycler consensus assemblies using Polypolish v0.6.1 [12], by aligning the corresponding short-reads to each assembly with BWA-MEM2 v2.2.1 [13], and using the filtered alignments obtained with the polypolish_insert_filter.py script for polishing. We removed circular contigs corresponding to pACYC184 from the assemblies of S2, S3, S4, S5, S6-1, and S7-1 because the long reads used to generate these assemblies came from tagged derivatives in the previous project [14], whereas the short-reads and isolates analysed in the present project correspond to the original, untagged isolates. In each assembly, we named the approximately 5 Mbp chromosomal sequence “chr” and subsequent circular sequences “pl1”, “pl2”, …, “pl*n*” in decreasing order of size. The exception was a 225.6 kb circular sequence in the S7-1 assembly, which was not obviously plasmid-like based on geNomad v1.12 [15] and was largely redundant with a chromosomal region; this sequence was named “circ_ext_chr.” We used seqkit v2.13.0 [16] to rotate S3_pl4 or reverse complement and rotate S7-1_pl9 for consistency with previous analyses [14].

#### 5. Prophage, bacteriocin and virulence factor screening

We screened the assemblies for prophage regions using geNomad v1.12. We then extracted candidate proviral regions and analyzed them with CheckV v1.1.1 to assess their completeness and quality (Table S2). In parallel, we screened the assemblies for bacteriocins using BAGEL4 [17]. We inspected genomic context of the identified areas of interest that included a core peptide and checked whether the core peptides matched functionally characterized *E. coli* bacteriocins. To validate candidate colicin/immunity loci we queried the bakta-predicted proteins from each assembly (extracted from the corresponding .faa files) against a custom colicin/immunity database adapted from [18] (Table S3) using BLASTp, with thresholds of amino-acid identity ≥ 85% and query coverage ≥ 20%. Separately, to validate candidate class II microcin loci we used MicSearch, previously known as Cinful v2 [19], which screens genome assemblies for such loci with BLAST- and HMMER-based homology searches. Based on the MicSearch results (Table S4), we extracted the chromosomal microcin clusters and manually curated their annotation, based on the annotation of the reference microcin clusters AJ009631 [20] and AJ515251 [21], as well as Ec NCTC1044 II from LR134092.1 [22], which includes the newly described microcin mccEN33 [23], referred to as EcW. We screened the assemblies for virulence genes with Abricate v05 [24], using the ecoli_vf database [25]. Genes associated with P-fimbriae (*pap*), capsule biosynthesis (*kps*), heme uptake (*chu*), aerobactin (*iuc* and *iut*) and salmochelin (*iro*) were identified and classified as chromosomal or plasmid-associated based on their contig location.

#### 6. Plasmid sequences comparisons

We performed an all-versus-all BLASTn comparison of the 64 plasmid sequences, retaining alignments with ≥ 80% nucleotide identity and an e-value $\leq 10^{-20}$. For each plasmid pair, we summarized local alignments to estimate the proportion of each plasmid covered by homologous sequence and the length-weighted mean nucleotide identity across aligned regions. We classified plasmid pairs as *near-identical* if they shared ≥ 98% nucleotide identity across ≥ 90% of both plasmid lengths, as showing *extensive backbone similarity* if they shared ≥ 95% identity across ≥ 50%, or as showing *partial sequence similarity* if they shared ≥ 95% identity across ≥ 10% (Table S5).

#### 7. Identification of pair- and sample- specific accessory genes

We identified pair-specific genes from the Panaroo gene presence-absence matrix and mapped them to the Bakta annotations to recover their genomic coordinates. We grouped pair-specific genes into genomic regions when they occurred on the same contig and were separated by no more than 20 kb, retaining regions including at least three genes. We assigned the same shared-region identifier to regions from the two strains when their gene sets overlapped with a Jaccard score of at least 0.1. For each strain pair, we then counted the number of pair-specific clusters. For the sample that contained four co-occurring strains (M11), we applied the same approach to identify sample-specific genes present in more than two strains from that sample, but absent from all other strains.

#### 8. Stability and dilution of inhibitory supernatants

We conserved all spotted cultures and supernatants at 4 °C. To assess the stability of the secreted inhibitory factors and test whether their activity was consistent with bacteriocin or phage-mediated inhibition [26], we selected twelve broadly inhibitory strain-condition-replicate combinations from the exponential-phase supernatant assay. Sevent to nine days after the original assays, we spotted serial dilutions of the stored supernatants onto lawns of all sixteen strains (Fig. S10).

#### 9. Permutation tests

We performed a series of custom permutation tests, in which, depending on the hypothesis tested, we used different label randomization schemes and test statistics. The rationale, randomization procedure, and test statistic for each individual test are described below.

First, to test whether sympatric pairs were more likely than expected to both belong to the A-B1 clade or share the same phylogroup, we used a label-permutation test in which we randomly reassigned clade or phylogroup labels among strains while keeping the sample membership of each strain fixed (and thus which pairs are classified as sympatric/allopatric). For each permutation, we calculated the fraction of sympatric pairs satisfying the condition of interest: both strains belonging to the A-B1 clade or both strains belonging to the same phylogroup. We then compared the observed fraction with the distribution of permuted values obtained under the corresponding null model.

Second, to test whether sympatric strain pairs were more similar in continuous genomic or phenotypic measurements than expected under random strain-to-sample assignment, we used a strain-sample permutation test. In this test, we randomly reassigned sample labels among strains while preserving the observed number of strains per sample and keeping fixed the pairwise distance/similarity values. These values included ANI similarities from the genome analyses described above; Euclidean and Jaccard distances between metabolic growth profiles, calculated using the dist function with the default and with method = "binary”, respectively; and normalized Hamming distances between interaction profiles, defined as the proportion of interaction outcomes that differed between two strains and thus capturing agreement in both inhibition and non-inhibition. Interaction-profile distances were evaluated from two perspectives: the lawn perspective, comparing strains in their susceptibility profile to the same set of spotted cultures/supernatants, and the spotted strain perspective, comparing strains in their inhibition profile on the same set of lawns. For each permutation, we classified each strain pair as sympatric or allopatric according to the permuted sample labels, and we calculated the difference between the mean value for sympatric pairs and that for allopatric pairs. All distance and similarity analyses included 120 unique strain pairs, with each pair represented once. We used the same strain-sample permutation test to assess whether strains isolated from the same sample were less likely to inhibit one another than strains isolated from different samples. We reduced the outcomes of the inhibition experiments to a single binary value per pair, indicating whether inhibition occurred in at least one direction; we excluded self-interactions here. For each permutation, we kept the binary inhibition outcome fixed for each strain pair and calculated the difference in proportions between sympatric and allopatric pairs. We used the same strain-sample permutation test to assess whether sympatric strain pairs were more likely than allopatric pairs to share at least one pair-specific accessory-gene cluster. For each permutation, we kept the binary outcome indicating the presence of at least one such cluster fixed for each strain pair and calculated the difference in proportions between sympatric and allopatric pairs.

Third, as a sensitivity analysis to account for potential confounding by genome-wide genetic distance in the phenotypic-distance analyses, we used a genetic-distance-stratified permutation test based on restricted permutation within exchangeability blocks [27]. We grouped pairwise comparisons into two genetic-distance bins, closely related vs. distantly related, corresponding to <2% and >2% nucleotide divergence (Fig. 2, Fig. S6), and randomily reassigned sympatric/allopatric labels only within each bin. This analysis does not model genetic distance as a continuous covariate; rather, it tests whether the observed difference between sympatric and allopatric pairs is greater than expected from random label assignment among pairs with broadly comparable genetic distances.

### Supplementary Figures

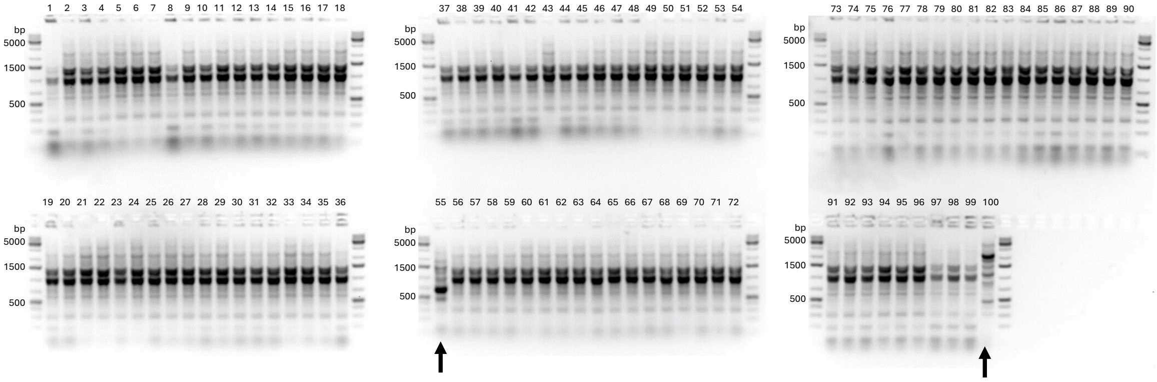


**Fig. S1 Representative images of REP-PCR profiles used to identify putatively distinct strains within a sample.** PCR products from 100 chromogenically selected colonies from a given microbiome sample were separated on 2% agarose gels. Lanes are labeled by colony number, and molecular-size markers are shown at the sides of each gel section. Colonies with matching banding patterns were assigned to the same putative strain, whereas distinct profiles were considered different putative strains. Arrows indicate profiles differing from the predominant pattern. In this example, from microbiome sample M6, the predominant profile corresponded to strain S6-1, colony 55 corresponded to strain S6-2, and colony 100 was identified as *Klebsiella michiganensis* (see Fig. S2 and Supp. Method 1).

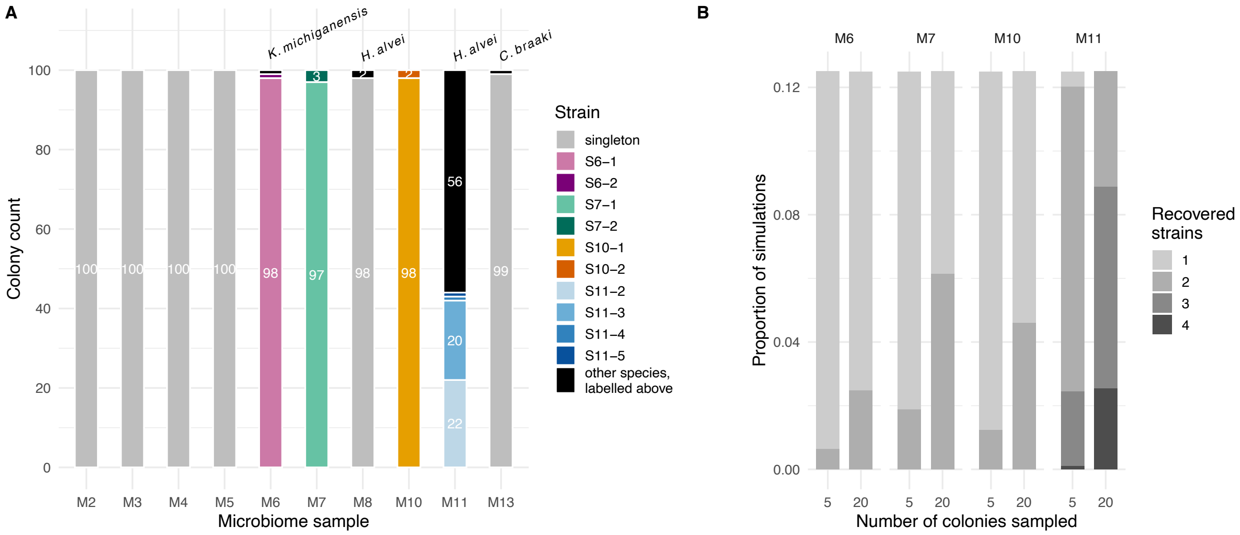



**Fig. S2 Absolute colony counts and effect of sampling depth on inferred *E. coli* strain richness. A** Absolute colony counts for each detected strain and for non-*E. coli* isolates across the ten microbiome samples. Bars show the number of colonies assigned to each strain among colonies initially selected as putative *E. coli* on chromogenic agar. Isolates initially labelled S6-3, S8-2, S11-1, and S13-2 were subsequently assigned to other species and excluded from downstream analyses. After species reassignment, we simplified the nomenclature by renaming S8-1 and S13-1 as S8 and S13, respectively, while retaining the S11-2, S11-3, S11-4, and S11-5 labels. *E. coli* strains detected as the only strain in a sample are grouped as *singleton* and shown in grey. Co-occurring *E. coli* strains are shown in sample-specific color palettes and labeled as in Fig. 1. Non-*E. coli* isolates are shown in black, with species identities indicated above the corresponding bars. White numbers within bar segments indicate colony counts. **B** Downsampling analysis of inferred *E. coli* strain richness in microbiome samples containing multiple *E. coli* strains (M6, M7, M10, and M11). For each sample, 10’000 simulations were performed by resampling colonies without replacement from the observed strain counts, drawing either 5 or 20 colonies per simulation. Stacked bars show the proportion of simulations in which one, two, three, or four strains were recovered.

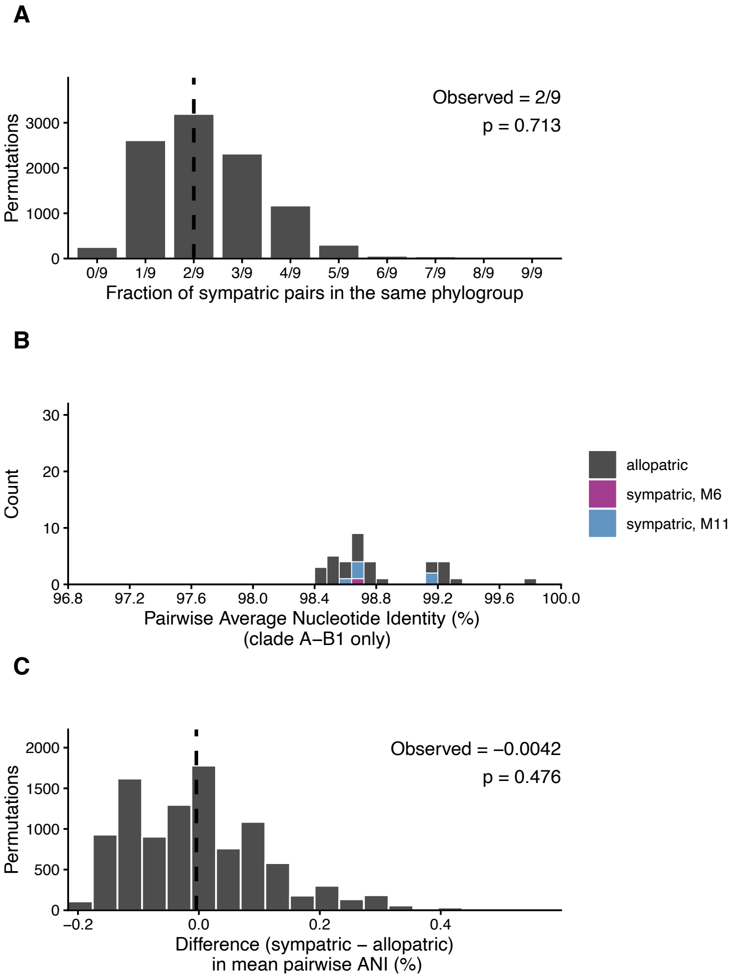



**Fig. S3 Sensitivity analyses for genomic relatedness of co-occurring strains.** **A** One-sided permutation test assessing whether sympatric strain pairs are enriched within the same individual phylogroup. In each permutation, phylogroup labels (A, B1, B2 and F) were randomly reassigned among strains while preserving the observed number of strains in each phylogroup, and the fraction of sympatric pairs belonging to the same phylogroup was recalculated. The dashed line indicates the observed fraction. **B** Subset distribution of pairwise average nucleotide identity (ANI) values shown in Fig. 2C, restricted to strain pairs within the A-B1 clade. Allopatric comparisons, defined as pairs of strains isolated from different microbiome samples, are shown in gray. Sympatric comparisons, defined as pairs of strains co-occurring within the same microbiome sample, are colored according to the corresponding sample. **C** One-sided permutation test assessing whether within the A-B1 clade, sympatric strain pairs have higher mean ANI than allopatric pairs. This analysis corresponds to Fig. 2D restricted to A-B1 strains. Sample labels were randomly reassigned among strains while preserving the observed number of strains per sample, and sympatric/allopatric status was reassessed for each pair. For each permutation, the mean ANI among sympatric pairs minus the mean ANI among allopatric pairs was calculated. The dashed line indicates the observed difference. Positive values indicate that mean ANI was higher among sympatric pairs than among allopatric pairs.

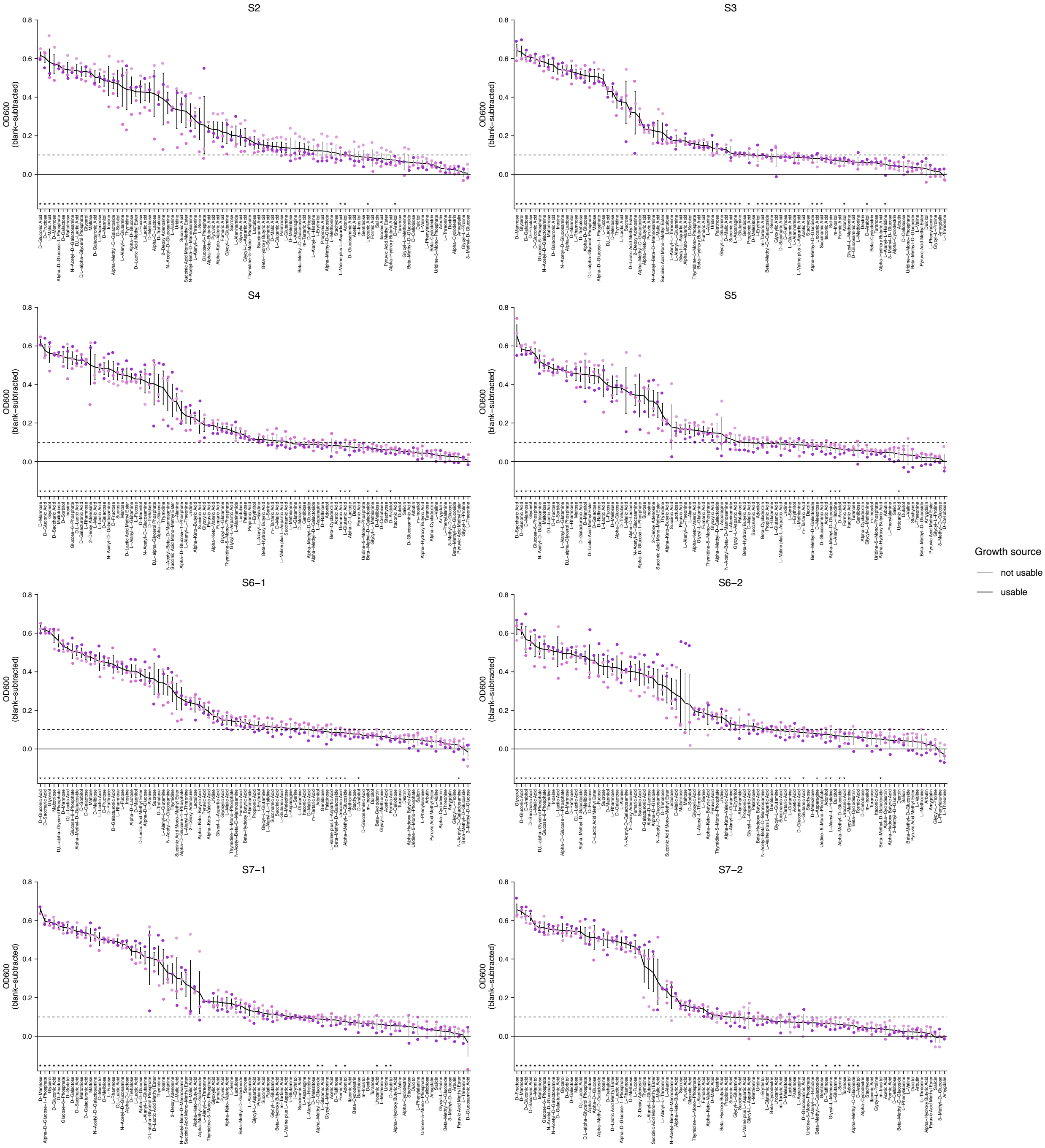


**Fig. S4** Raw data underlying Fig. 3 and Fig. S3. OD600nm reached by each strain (displayed in different panels) across the 95 single-carbon-source environments tested (rearranged within each panel based on mean by descending order). Dots show individual replicates, and the line connects the mean across growth substrates. Error bars represent standard error of mean (SE), and their color highlights the outcome of mean-SE: black if it is above the threshold 0.1 (dotted line) and grey if it is below, with corresponding substrates considered usable by a given strain or not, respectively. The 67 growth substrates usable by at least one of the strains (and thus included in downstream analyses and displayed on Fig. 3a and S5a) are labelled with a star on the bottom.

**Continued on next page.**

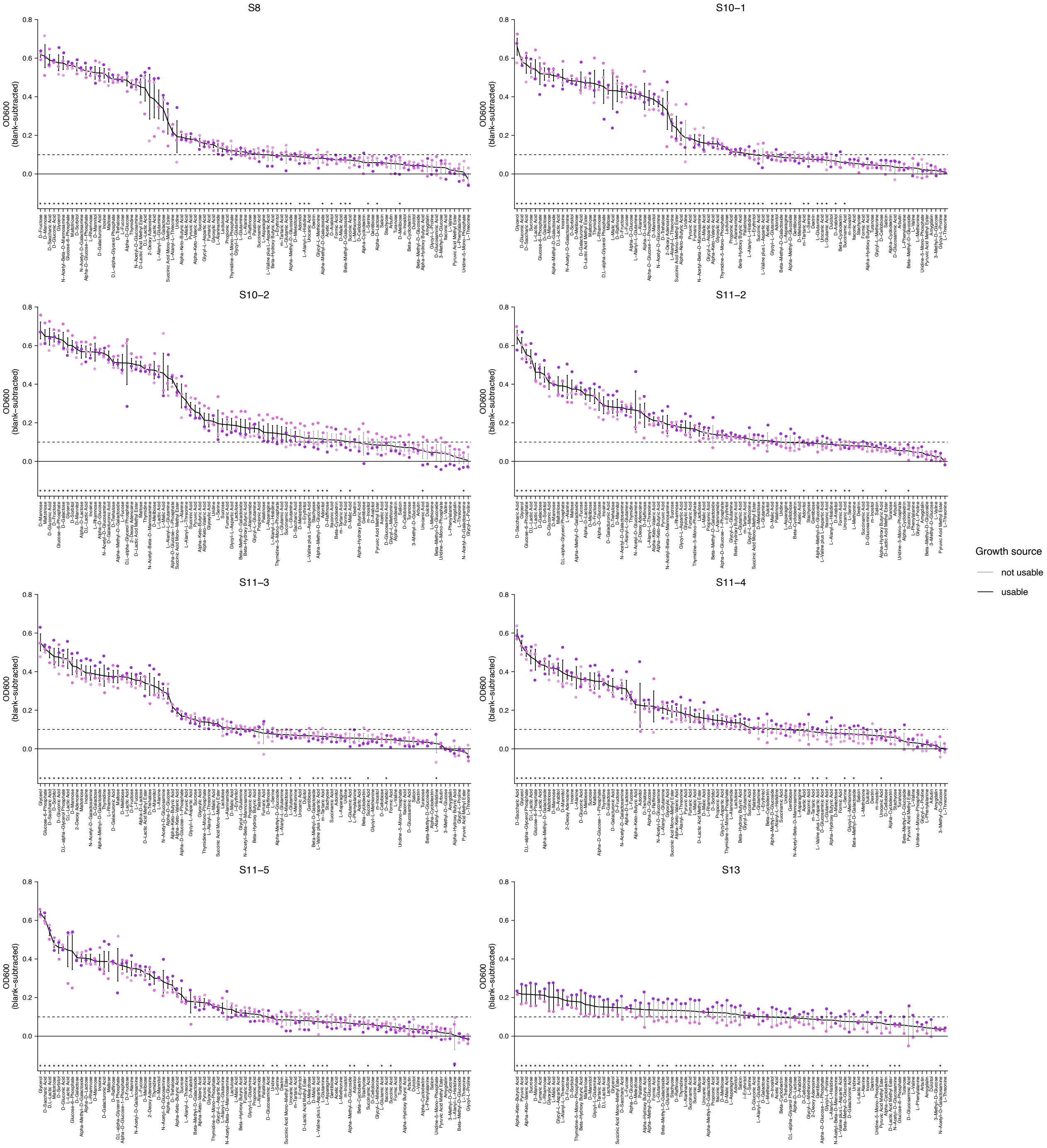


**Fig. S4** continuation.

Note that S13 only has two replicates because, during data analysis, we found that the first replicate clearly stood out from the other two. We therefore plated serial dilutions from one of the wells, Alpha-D-glucose, for all three replicates on LB agar plates. In the first replicate, we observed two distinct colony morphologies, indicating contamination by another strain; this replicate was therefore excluded.

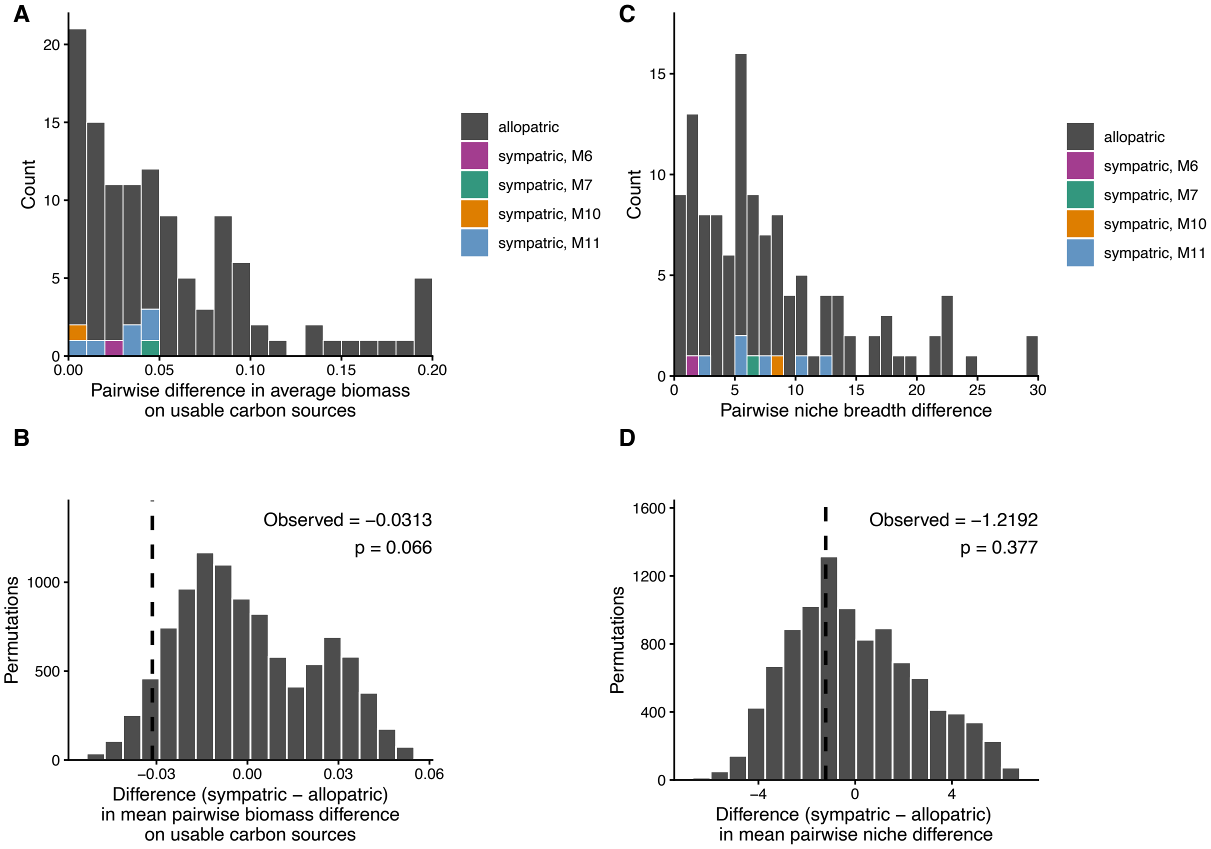



**Fig. S5 Pairwise differences in metabolic profile summary metrics. A,C** Distributions of pairwise differences in average biomass production across usable carbon sources (A) and niche breadth (C), corresponding to the underlying strain-level summary metrics shown in Fig. 1D and Fig. 1E, respectively. Allopatric comparisons, defined as pairs of strains isolated from different microbiome samples, are shown in gray. Sympatric comparisons, defined as pairs of strains co-occurring within the same microbiome sample, are colored according to the corresponding sample(M6, M7, M10, M11; see legend on the right). **B,D** One-sided permutation tests of whether sympatric strain pairs are more similar than allopatric pairs in average biomass production across usable (B) and niche breadth (D) across all strains. Dashed lines indicate the observed difference in mean pairwise difference, calculated as sympatric minus allopatric. Negative values indicate that sympatric pairs differ less than allopatric pairs for the corresponding summary metric.

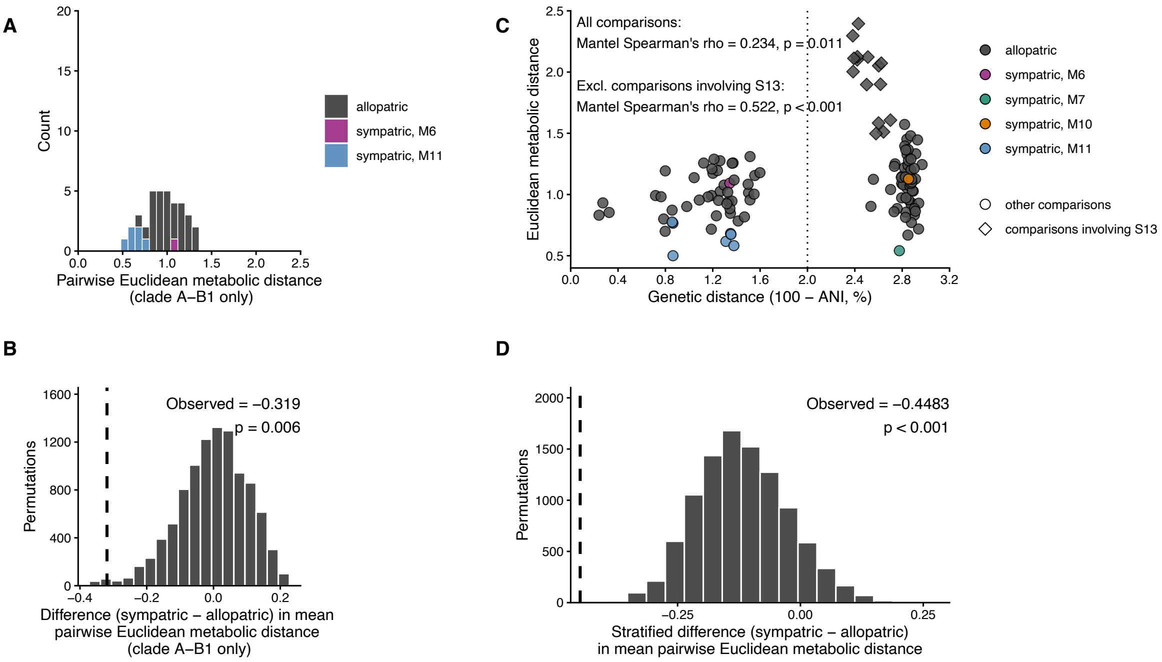



**Fig. S6 Genomic context of metabolic similarity.** **A** Subset distribution of pairwise Euclidean metabolic distances shown in Fig. 3B, restricted to strain pairs within the A-B1 clade. Allopatric comparisons are shown in gray, and sympatric comparisons are colored according to the corresponding sample. **B** One-sided permutation test comparing the mean Euclidean metabolic distance of sympatric and allopatric strain pairs within the A-B1 clade. The dashed line indicates the observed difference in mean distance, calculated as sympatric minus allopatric. Negative values indicate lower metabolic distances among sympatric pairs than among allopatric pairs. **C** Pairwise Euclidean metabolic distances calculated from quantitative Biolog growth profiles (Fig. 3B) are plotted against pairwise genetic distance, defined as 100 − genome-wide average nucleotide identity (ANI; Fig. 2C), for all strain pairs. Allopatric comparisons, defined as pairs of strains isolated from different microbiome samples, are shown in gray. Sympatric comparisons, defined as pairs of strains co-occurring within the same microbiome sample, are colored by sample identity (M6, M7, M10, and M11). Comparisons involving S13, a genomically and metabolically divergent strain, are distinguished from others with a diamond shape. The associations between genetic and metabolic distance matrices were assessed using Mantel tests with Spearman rank correlation. Mantel Spearman’s rho and permutation-based p-values are shown for all comparisons and after excluding comparisons involving S13. The association strengthened after S13 exclusion, indicating that the positive relationship between genetic and metabolic distance was not driven by this divergent strain and was, if anything, underestimated. The vertical dotted line shows the 2% genetic-distance threshold used to classify strain pairs as genetically close or distant for the genetic-distance-stratified permutation in D. **D** One-sided stratified permutation test assessing whether sympatric strain pairs have lower Euclidean metabolic distances than allopatric strain pairs after controlling for genome-wide genetic distance. Unlike the sample-label permutation test in Fig. 3C, this analysis does not reassign strains to microbiome samples or recalculate sympatric/allopatric status. Instead, Euclidean metabolic distances were kept fixed, and the observed sympatric/allopatric labels were reshuffled, but only within genetic-distance bins (“close” or “distant”), preserving the number of sympatric and allopatric labels within each bin. For each permutation, the mean Euclidean distance among sympatric pairs minus the mean Euclidean distance among allopatric pairs was calculated. The dashed line indicates the observed difference in mean distance. Negative values indicate lower metabolic distance among sympatric pairs than among allopatric pairs with comparable genetic distance.

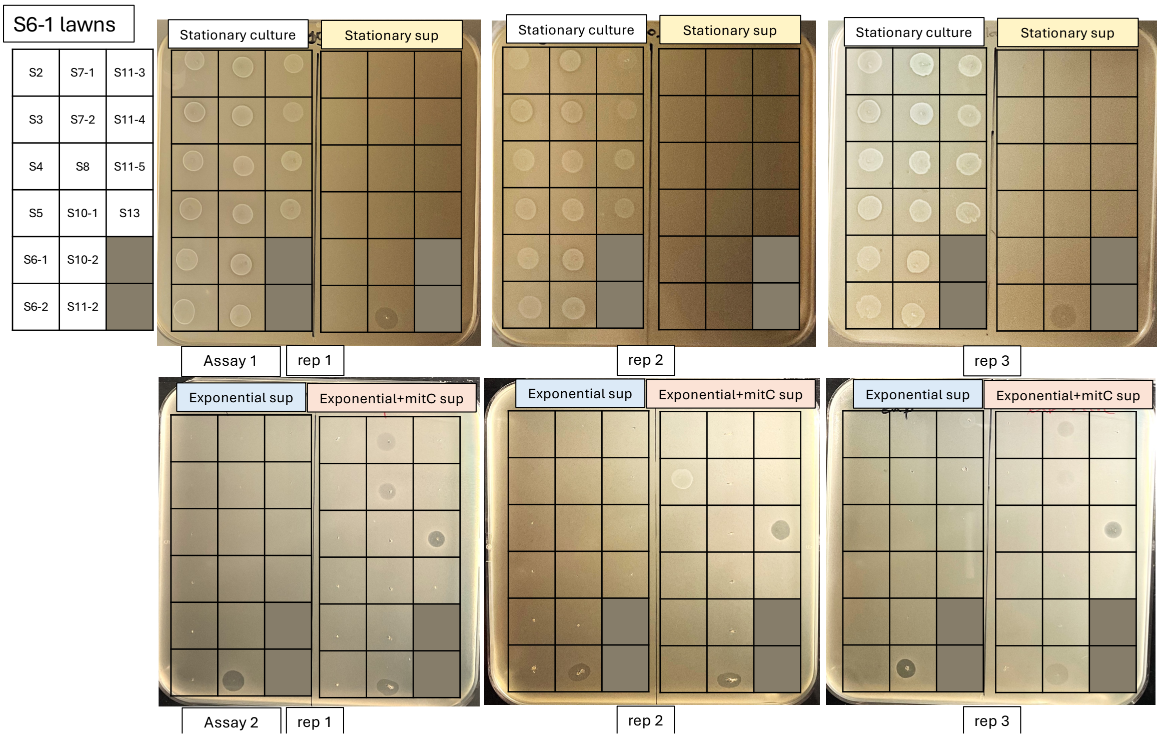


**Fig. S7 Representative images of agar inhibition assays**. We measured pairwise inhibition using two assays, each including two conditions. In the first assay (Assay 1, top row), we recorded inhibition of stationary-phase producer cultures and their corresponding sterile-filtered supernatants (spotted on the left and right half of the plate and labeled here on top in white and yellow, respectively). In the second assay (Assay 2, bottom row), we recorded inhibition of sterile-filtered supernatants from exponential-phase cultures grown without or with mitomycin C (spotted on the left and right half of the plate and labeled here on top in blue and coral, respectively). Each assay was performed three times on different days (labeled here rep1, rep2 and rep3 on the bottom), with cultures or supernatants from all strains and conditions spotted on the same lawns. Zones of clearing around the spot, or increased transparency in the lawn, were scored as inhibition. The three replicates for each assay are shown for lawns of S6-1, the strain most frequently inhibited across conditions. The layout of producer strains on the plate is indicated at the top left. *mitC* = mitomycin C; *sup* = sterile-filtered supernatant; *rep* = biological replicate.

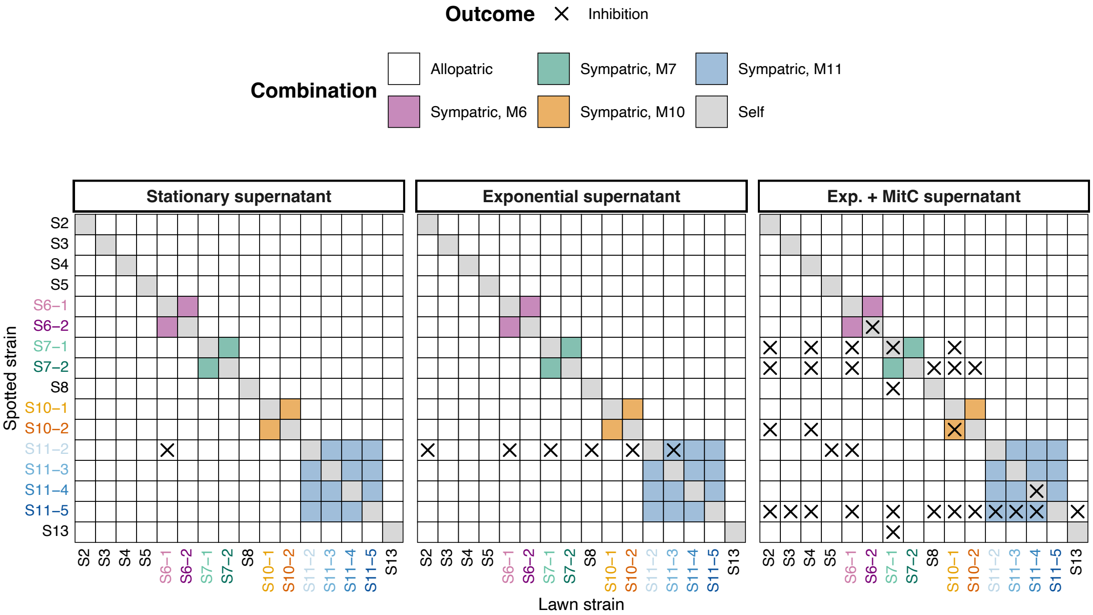


**Fig. S8 Pairwise inhibition among the sixteen *E. coli* strains in agar-based assays.** Binary inhibition outcomes from supernatants conditions (see Fig. S7 and Materials and Methods). Rows indicate spotted strains and columns indicate lawn strains. Inhibition was scored as present when detected in at least two of three replicates and is indicated by crosses in a tile. Tile background indicate sympatric comparisons between strains isolated from the same microbiome sample and are colored according to sample identity (M6, M7, M10, and M11); allopatric comparisons are outlined in dark gray, and self-comparisons in light gray. *mitC* = mitomycin C

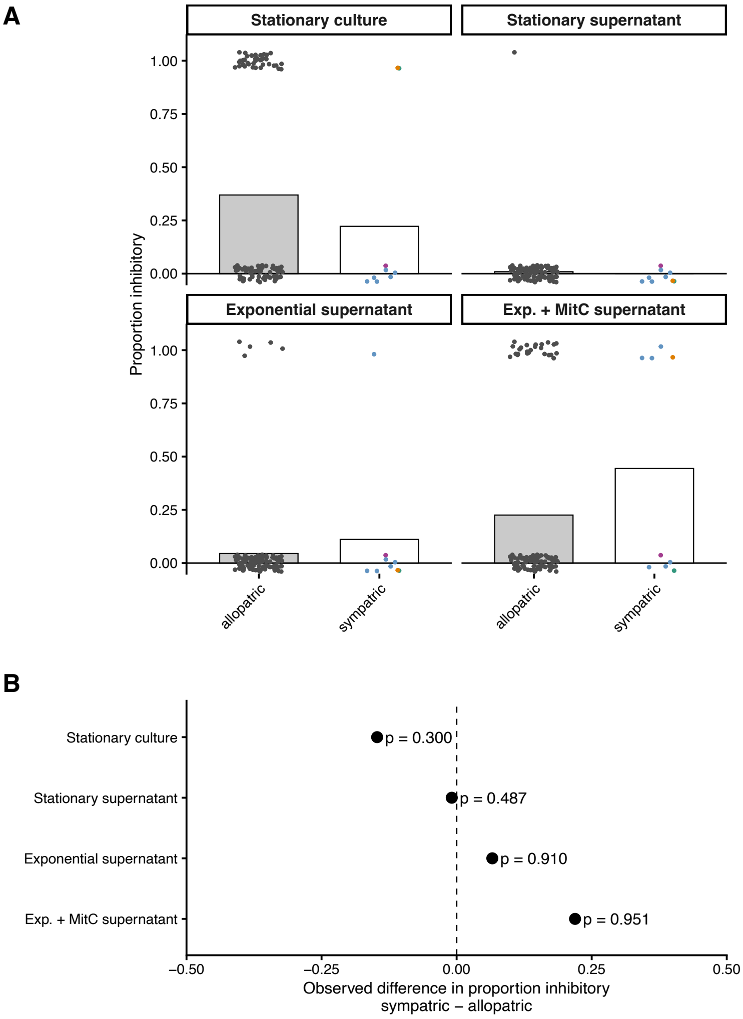


**Fig. S9 Proportion of inhibitory strain pairs across assay conditions.** **A** Proportion of strain pairs showing inhibition under four assay conditions: stationary-phase culture, stationary-phase supernatant, exponential-phase supernatant, and mitomycin C-induced exponential-phase supernatant. For each strain pair, inhibition was scored as present if either strain inhibited the other and as absent if no inhibition occurred in either direction. Bars indicate the proportion of inhibitory interactions within each group (allopatic vs sympatric see bottom x-axis) and assay condition (four panels). The bars for allopatric pairs, defined as pairs of strains isolated from different microbiome samples, are shown in gray and those for sympatric pairs, defined as pairs of strains co-occurring within the same microbiome sample, are shown in white. Individual binary pairwise outcomes are overlaid as jittered points, with non-inhibitory and inhibitory pairs plotted at 0 and 1, respectively. Allopatric pairs are shown in gray, whereas sympatric pairs are colored according to microbiome sample identity, as elsewhere in the manuscript. **B** Observed difference in the proportion of inhibitory pairs between sympatric and allopatric strain pairs, calculated as sympatric minus allopatric. Positive values indicate a higher frequency of inhibition among sympatric pairs, whereas negative values indicate a higher frequency among allopatric pairs. The dashed vertical line denotes no difference. For each assay condition, a one-sided permutation test assessed whether inhibitory interactions were depleted among sympatric pairs relative to allopatric pairs; permutation-based $p$-values are shown beside the corresponding difference. *mitC* = mitomycin C

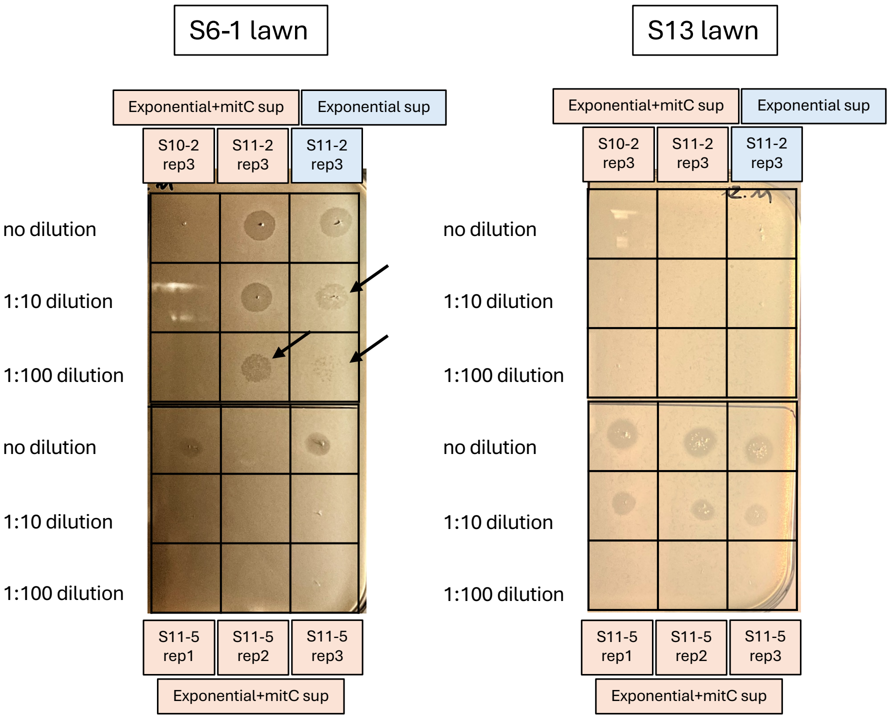



**Fig. S10 Representative images of supernatant dilution spotting** Selected sterile-filtered supernatants from exponential-phase cultures grown in the presence or absence of mitomycin C were spotted undiluted and at 1:10 and 1:100 dilutions onto lawns of all strains. Here representative results are shown for the lawns S6-1 and S13 and supernatants from S10-2, S11-2, and S11-5, with the strain, treatment condition, and biological replicate indicated above or below each set of spots. Dilution of the untreated S11-2 supernatant produced discrete plaques on the S6-1 lawn, indicated by arrows. Supernatants from S10-2 and S11-5 produced diffuse or weak clearing rather than discrete plaques. The appearance of separated plaques following dilution is consistent with a bacteriophage, underlying inhibition of S6-1 by S11-2. *mitC* = mitomycin C; *sup* = sterile-filtered supernatant; *rep* = biological replicate.

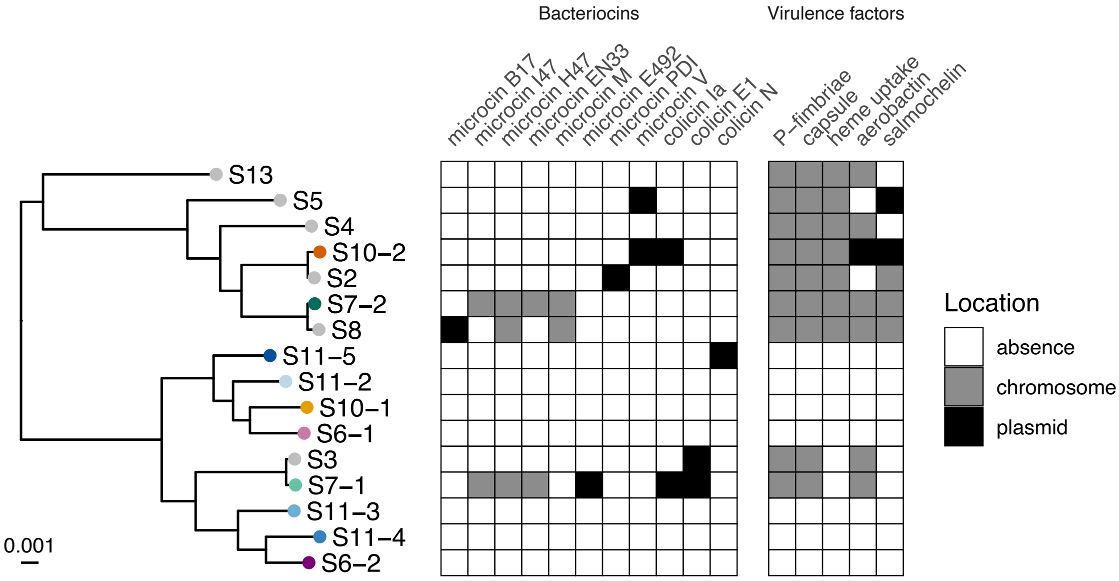


**Fig. S11 Distribution and genomic location of putative bacteriocins and virulence factors across the sixteen *E. coli* strains.** The midpoint-rooted maximum-likelihood phylogeny on the left is reproduced from Fig. 2A. The heat maps on the right show the distribution and genomic location of predicted bacteriocin genes (as in Fig. 4B) and selected virulence factors, including P-fimbriae (*pap*), capsule biosynthesis (*kps*), heme uptake (*chu*), aerobactin (*iuc/iut*), and salmochelin (*iro*). Rows are aligned with the corresponding tree tips, with strains ordered according to their phylogenetic relationships. Black tiles indicate plasmid localization, gray tiles indicate chromosomal localization, and white tiles indicate that no corresponding gene was detected or that only a partial gene sequence was identified (as for colicin Ia in strain S5; Table S3).

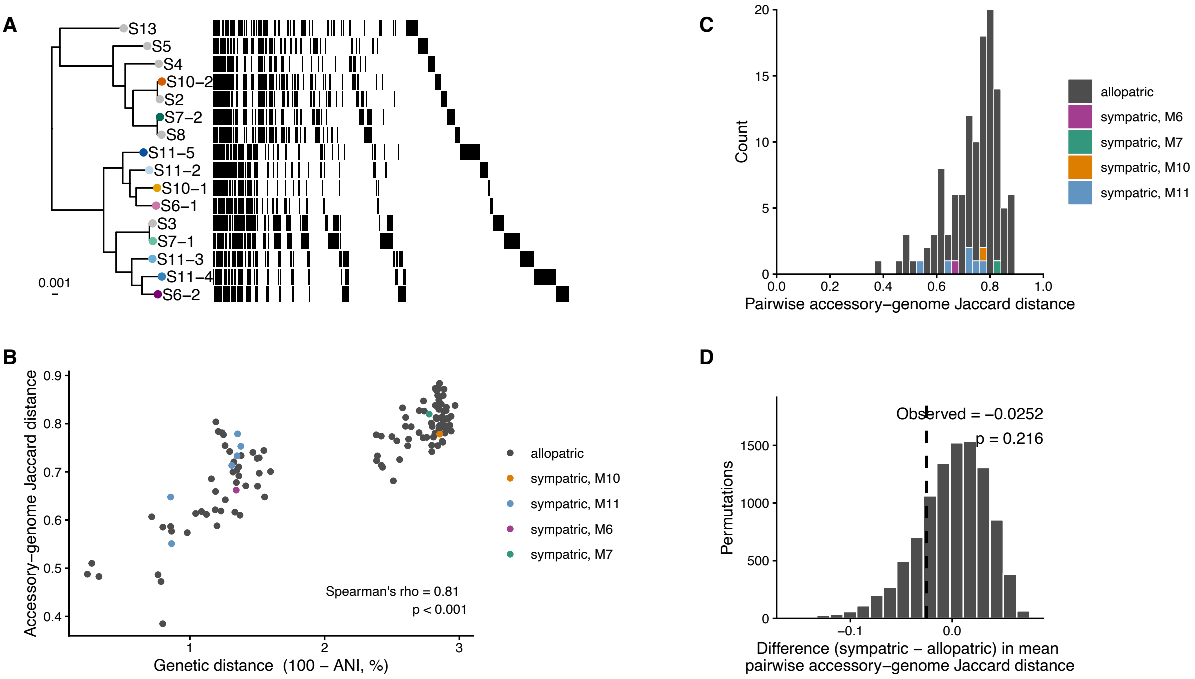



**Fig. S12 Accessory genome A** Presence-absence matrix of accessory genes aligned with the midpoint-rooted maximum-likelihood phylogeny reproduced from Fig. 2A. Each row corresponds to a tree tip, and each column represents an accessory gene. Black indicates gene presence and white indicates absence. **B** Pairwise accessory-genome Jaccard distances plotted against pairwise genetic distance, defined as 100 − genome-wide average nucleotide identity (ANI; Fig. 2C), for all strain pairs. Allopatric comparisons are shown in gray, and sympatric comparisons are colored according to the corresponding microbiome sample. Spearman’s rank correlation coefficient and associated p-value are indicated. **C** Distribution of pairwise accessory-genome jaccard distances. Allopatric comparisons are shown in gray, and sympatric comparisons are colored according to the corresponding sample. **D** One-sided permutation test comparing the mean pairwise accessory-genome jaccard distance among sympatric and allopatric strain pairs. The dashed line indicates the observed difference in mean distance, calculated as sympatric minus allopatric. Negative values indicate lower accessory-genome jaccard distance among sympatric pairs than among allopatric pairs.

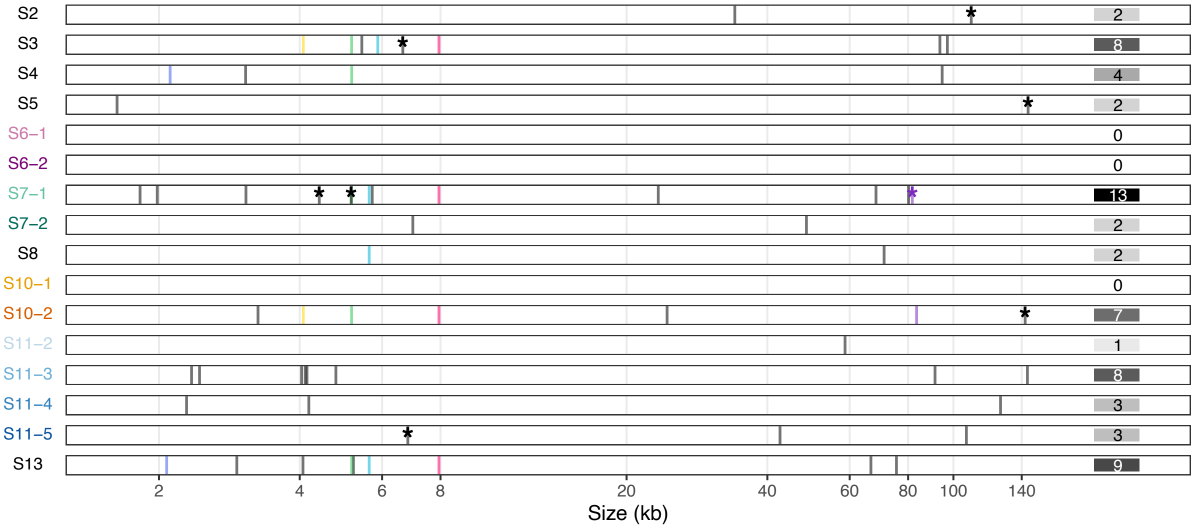


**Fig. S13 Distribution of plasmid sequences in the sixteen *E. coli* assemblies.** Each horizontal facet represents the genome assembly of one strain (labelled on the left), with vertical ticks for each plasmid sequence, arranged on the log10 scale x-axis based on its size (kb). The shaded box on the right of each facet indicates the total number of plasmid sequences in the corresponding assembly, with darker shading corresponding to higher counts. Ticks of the same color indicate sets of nearly identical plasmids shared among assemblies (≥90% coverage of both plasmid lengths and ≥98% nucleotide identity); corresponding pairwise comparisons are provided in Table S5. Plasmid ticks marked with an asterisks show bacteriocin-encoding plasmids: S2_pl1: microcin PDI; S3_pl4: colicin E1; S5_pl1: interupted colicin Ia (Table S3) and microcin V; S7-1_pl1: colicin Ia; S7-1_pl9: colicin E1, S7-1_pl10: microcin E492; S10-2_pl1: colicin Ia and microcin V; S11-5_pl3 colicin N. Plasmids are named “pl1,” “pl2,” …, “pln” in decreasing order of size, so reading from right to left.

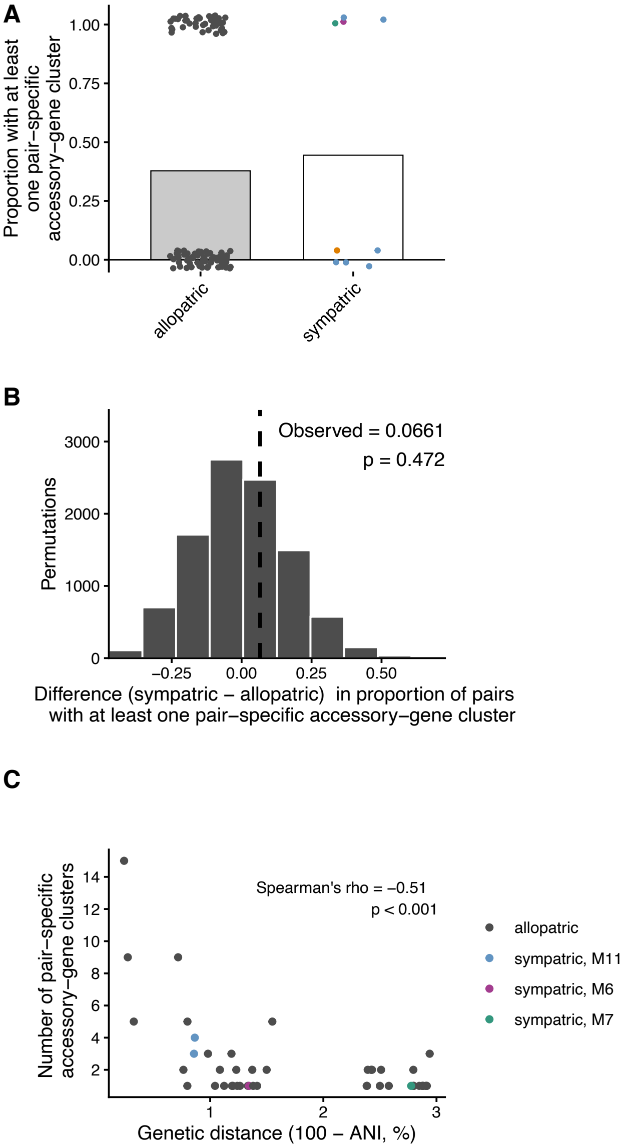


**Fig. S14 Pair-specific accessory-gene clusters A** Proportion of pairs with at least one pair-specific accessory-gene cluster within each group (allopatic vs sympatric, see bottom x axis and grey vs white bar respectively). Individual binary outcomes are overlaid as jittered points plotted at 0 and 1, with microbiome sample identity colors for sympatric pairs, as elsewhere in the manuscript. **B** One-sided permutation test comparing the proportion of strain pairs with at least one pair-specific accessory-gene cluster between sympatric and allopatric comparisons. The dashed line indicates the observed difference in proportions, calculated as sympatric minus allopatric. Positive values indicate a higher proportion among sympatric pairs. **C** Number of pair-specific accessory-gene clusters plotted against pairwise genetic distance, defined as 100 − genome-wide average nucleotide identity (ANI; Fig. 2C). Allopatric comparisons are shown in gray, and sympatric comparisons are colored according to microbiome sample identity. Spearman’s rank correlation coefficient and associated p-value are indicated.

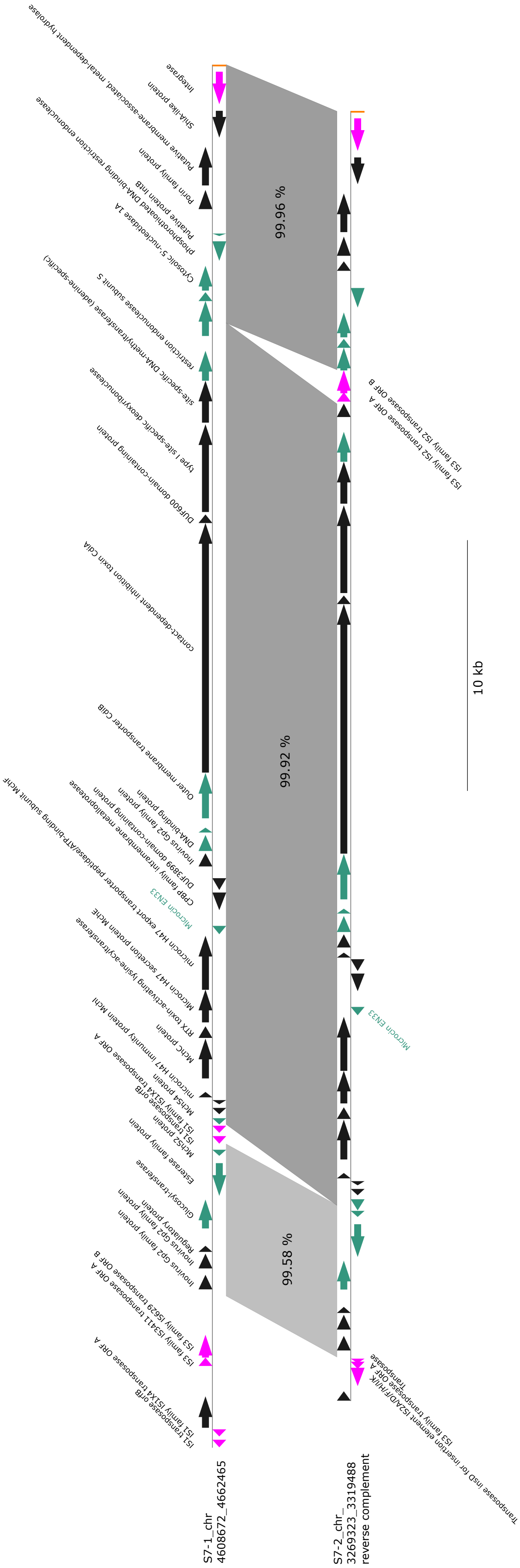


**Fig. S15 Genomic island shared by S7-1 and S7-2**. The chromosomal region encompassing the gene cluster specific to the pair S7-1 and S7-2 (S7_R1, Table S6) was subsequently predicted to be a genomic island using the IslandPath-DIMOB [28] prediction method implemented in IslandViewer 4 [29]. The predicted island extends from the IS3 family IS629 transposase ORF B (left) to the putative membrane-associated, metal-dependent hydrolase (right). It encompasses several antagonism-related determinants, including the microcin I47/H47 biosynthesis gene cluster, microcin EN33, and a putative contact-dependent growth inhibition (CDI) system.

The chromosomal regions S7-1_chr_4608672-4662465 (53794 bp) and S7-2_chr_3269323-3319488 (50166 bp), were extracted from the full-genome Bakta GenBank annotation files and visualized the pyGenomeViz [30] web interface, with the latter region reverse-complemented to facilitate comparison. We selected regions that extend beyond the pair-specific gene cluster to include the tRNA-Phe locus at the right end and several upstream coding sequences (CDS) at the left end, allowing comparison of the surrounding genomic context. Arrows represent annotated coding sequences and indicate their orientation. CDS assigned to the pair-specific gene cluster based on Panaroo accessory gene analysis are highlighted in green, insertion sequences and integrases in magenta, and the tRNA-Phe locus in orange. Grey polygons connect homologous nucleotide regions between the two islands, based on the MUMmer nucleotide comparison method, with sequence identity indicated for each alignment block.

For the upper sequence (S7-1_chr_4608672-4662465), all automatically assigned product annotations (except ‘hypothetical proteins’) are displayed without manual curation. The only exception is the CDS immediately downstream of the H47 biosynthesis cluster, which was called and annotated as *hypothetical protein* that we identified as microcin EN33 precursor and additionally labelled as such in green. For the lower sequence (S7-2_chr_3269323-3319488), only product annotations differing from those of the upper sequence are displayed, again excluding hypothetical proteins.

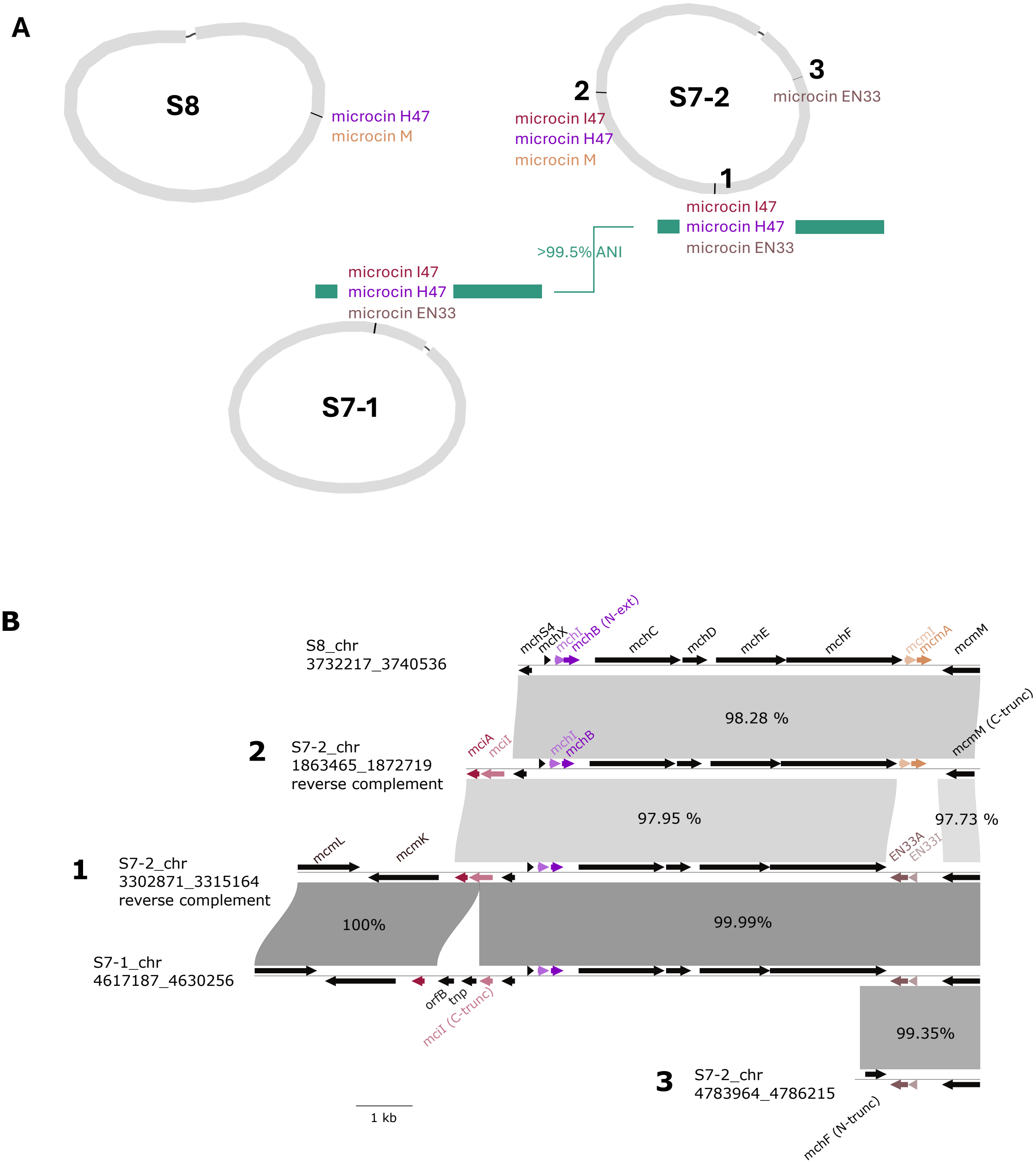


**Fig. S16 Chromosomal microcin loci**. **A** Schematic overview of the chromosomal locations and content of the microcin loci identified in S8, S7-1, and S7-2. S7-2 harbours three chromosomal microcin loci: locus 1, located within the S7-1/S7-2-specific genomic island (green bar; automatically assigned CDS product annotations in this region are shown in Fig. S15), comprises I47/H47- and EN33-associated genes; locus 2 comprises additional I47/H47-associated genes together with microcin M-associated genes; and locus 3 represents additional EN33-related genes. S8 carries a locus with I47/H47- and microcin M-associated genes. **B** Microcin loci visualized using the pyGenomeViz [30] web interface based on gbk annotation files extracted from the the gbk Bakta annotation files of the full genomes and subsequently manually curated by comparison with the reference microcin loci AJ009631 [20] and AJ515251 [21] and the two loci from EcLR134092 [22]. The resulting annotation files are publicly available as: ERZ30694575 (S7-1 locus), ERZ30694576 (S7-2 locus 1), ERZ30694577 (S7-2 locus 2), ERZ30694578 (S7-2 locus 3) and ERZ30694579 (S8 locus), respectively. We reassigned gene identities where Bakta annotations were inconsistent with conserved sequence homology and gene order, we manually added or redefined small precursor, immunity, and accessory genes missed or incorrectly delimited by the automated annotation, and we explicitly annotated truncated or extended homologues (C-trunc, C-terminal truncation; N-trunc, N-terminal truncation; N-ext, N-terminal extension). Note that for *mchB,* two potential in-frame translation initiation sites have been described, corresponding to precursor peptides of 97 and 75 amino acids [31]. Bakta annotated the longer form in S8 (labelled N-ext) and the shorter form in S7-2 locus 2. For loci in which Bakta failed to annotate *mchB* (S7-1 locus and S7-2 locus 1), we used the shorter form as reference for manual curation, following Rodríguez et al. [31]. Arrows represent coding sequences and indicate their orientation. The four microcin precursor genes (*mciA, mchB, mcmA,* and *EN33A*) are highlighted in distinct colours, matching those used in panel A and Table S4), with their respective immunity genes (*mciI, mchI, mcmI,* and *EN33I*) shown in corresponding lighter shades. Gene designations follow the nomenclature proposed by Mortzfeld et al. [32], in which the suffixes *A* and *I* denote antimicrobial precursor and immunity genes, respectively, with the exception of *mchB,* for which the historically established gene designation is retained. The microcin locus embedded in the S7-1/S7-2-specific genomic island is nearly identical between the two strains; the locus in S7-1 differs from S7-2 locus 1, by the presence of insertion sequences that truncate the C-terminal of mciI and one single nucleotide polymorphism (resulting in a non-synonymous in mchI serine in S7-1 > tyrosine in S7-2). The two other microcin loci in S7-2 show greater sequence divergence from S7-2 locus 1 and the microcin locus in S8.

| Sample | Strain | Sequence type | Phylogroup | Clade | Assembly_accession | BioProject_accession |
| --- | --- | --- | --- | --- | --- | --- |
| M2 | S2 | 95 | B2 | B2–F | GCA_990210729 | PRJEB80311 |
| M3 | S3 | 13382 | A | A–B1 | GCA_990210730 | PRJEB80311 |
| M4 | S4 | 1193 | B2 | B2–F | GCA_990210722 | PRJEB80311 |
| M5 | S5 | 83 | B2 | B2–F | GCA_990210724 | PRJEB80311 |
| M6 | S6–1 | 18099 | A | A–B1 | GCA_990210725 | PRJEB80311 |
| M6 | S6–2 | 11028 | B1 | A–B1 | GCA_990210719 | PRJEB129920 |
| M7 | S7–1 | 3877 | B1 | A–B1 | GCA_990210718 | PRJEB80311 |
| M7 | S7–2 | 73 | B2 | B2–F | GCA_990210726 | PRJEB129920 |
| M8 | S8 | 73 | B2 | B2–F | GCA_990210728 | PRJEB129920 |
| M10 | S10–1 | 10987 | A | A–B1 | GCA_990210721 | PRJEB129920 |
| M10 | S10–2 | 95 | B2 | B2–F | GCA_990210731 | PRJEB129920 |
| M11 | S11–2 | 1079 | A | A–B1 | GCA_990210732 | PRJEB129920 |
| M11 | S11–3 | 1429 | B1 | A–B1 | GCA_990210723 | PRJEB129920 |
| M11 | S11–4 | 5295 | B1 | A–B1 | GCA_990210727 | PRJEB129920 |
| M11 | S11–5 | 1252 | A | A–B1 | GCA_990210717 | PRJEB129920 |
| M13 | S13 | 59 | F | B2–F | GCA_990210720 | PRJEB129920 |

**Table S1 Overview of *E. coli* strains isolated and sequenced.** For each strain, the corresponding sample it originated from (Fig. 1), multilocus sequence type, phylogroup, clade (Fig. 2a), genome assembly accession and BioProject accession are provided. Rows are coloured according to the strain colour scheme used throughout the study, with singleton strains left unshaded.

| Candidate prophage ID (geNomad) | Sequence length (bp) | Provirus (CheckV) | Proviral length (bp) | Total genes | Viral genes | Host genes | CheckV quality | Completeness (%) | Completeness method | Host contamination (%) | k–mer frequency |
|---|---|---|---|---|---|---|---|---|---|---|---|
| S2_chr_1167417_1211320 | 43904 | No | NA | 54 | 38 | 0 | High | 90.29 | AAI–based | 0 | 1 |
| S2_chr_1601407_1639208 | 37802 | No | NA | 53 | 30 | 1 | High | 100 | AAI–based | 0 | 1.02 |
| S2_chr_3311695_3353175 | 41481 | No | NA | 58 | 37 | 1 | High | 100 | AAI–based | 0 | 1 |
| S2_chr_3616893_3660840 | 43948 | No | NA | 63 | 46 | 1 | High | 100 | AAI–based | 0 | 1 |
| S2_chr_4538337_4581842 | 43506 | Yes | 33842 | 58 | 4 | 4 | High | 100 | AAI–based | 22.21 | 2.92 |
| S2_chr_4785034_4831637 | 46604 | No | NA | 56 | 34 | 2 | High | 99.72 | AAI–based | 0 | 1 |
| S2_chr_4932692_4982857 | 50166 | Yes | 40272 | 68 | 43 | 7 | Complete | 100 | Provirus | 19.72 | 1 |
| S2_pl1_78595_109168 | 30574 | No | NA | 40 | 3 | 2 | Low | 33.38 | HMM–based | 0 | 1.01 |
| S3_chr_161752_210240 | 48489 | Yes | 44386 | 64 | 44 | 5 | High | 95.09 | AAI–based | 8.46 | 1 |
| S3_chr_1622683_1659326 | 36644 | No | NA | 47 | 31 | 2 | High | 100 | AAI–based | 0 | 1 |
| S3_chr_1963346_1983372 | 20027 | No | NA | 22 | 9 | 0 | Low | 49.87 | AAI–based | 0 | 1 |
| S3_chr_3698772_3750251 | 51480 | Yes | 46522 | 70 | 42 | 4 | Medium | 78.29 | HMM–based | 9.63 | 1 |
| S3_chr_3947250_3996796 | 49547 | No | NA | 65 | 43 | 2 | High | 100 | AAI–based | 0 | 1 |
| S3_chr_4120174_4161585 | 41412 | No | NA | 59 | 42 | 1 | High | 90.54 | AAI–based | 0 | 1 |
| S3_chr_4644726_4722093 | 77368 | No | NA | 125 | 61 | 4 | High | 100 | AAI–based | 0 | 1 |
| S3_chr_4813215_4866215 | 53001 | No | NA | 67 | 34 | 4 | High | 100 | AAI–based | 0 | 1 |
| S4_chr_286894_321563 | 34670 | No | NA | 42 | 30 | 2 | High | 100 | AAI–based | 0 | 1 |
| S4_chr_2131849_2178001 | 46153 | No | NA | 60 | 37 | 2 | High | 99.07 | AAI–based | 0 | 1 |
| S4_chr_2194076_2222929 | 28854 | Yes | 23714 | 32 | 12 | 6 | Medium | 57.12 | AAI–based | 17.81 | 1 |
| S4_chr_2321955_2370871 | 48917 | No | NA | 65 | 42 | 1 | High | 94.69 | AAI–based | 0 | 1 |
| S4_chr_2640409_2655612 | 15204 | No | NA | 23 | 11 | 0 | High | 100 | AAI–based | 0 | 1 |
| S5_chr_2459503_2469738 | 10236 | No | NA | 15 | 3 | 0 | Low | 21.1 | AAI–based | 0 | 1 |
| S5_chr_2829477_2868628 | 39152 | Yes | 36137 | 49 | 30 | 5 | High | 100 | AAI–based | 7.7 | 1 |
| S5_chr_3619220_3667425 | 48206 | Yes | 45285 | 57 | 38 | 4 | High | 100 | AAI–based | 6.06 | 1 |
| S5_chr_3877454_3930130 | 52677 | Yes | 46481 | 76 | 49 | 6 | High | 100 | AAI–based | 11.76 | 1 |
| S5_chr_4211837_4247521 | 35685 | No | NA | 46 | 30 | 2 | High | 100 | AAI–based | 0 | 1 |
| S6–1_chr_175100_210634 | 35535 | No | NA | 45 | 31 | 2 | High | 100 | AAI–based | 0 | 1 |
| S6–1_chr_3283619_3331512 | 47894 | Yes | 44098 | 60 | 41 | 4 | High | 94.35 | AAI–based | 7.93 | 1 |
| S6–1_chr_4139102_4192497 | 53396 | No | NA | 58 | 36 | 6 | High | 100 | AAI–based | 0 | 1 |
| S6–1_chr_4396481_4453032 | 56552 | Yes | 46414 | 71 | 31 | 13 | Complete | 100 | Provirus | 17.93 | 1 |
| S6–2_chr_242938_275718 | 32781 | No | NA | 44 | 30 | 2 | High | 97.68 | AAI–based | 0 | 1 |
| S6–2_chr_1650811_1699083 | 48273 | No | NA | 58 | 31 | 1 | High | 100 | AAI–based | 0 | 1 |
| S6–2_chr_1972125_2016842 | 44718 | No | NA | 72 | 52 | 0 | High | 100 | AAI–based | 0 | 1 |
| S6–2_chr_2894707_2930378 | 35672 | Yes | 24680 | 44 | 14 | 11 | Low | 41.39 | HMM–based | 30.81 | 1 |
| S6–2_chr_3149774_3163869 | 14096 | No | NA | 19 | 9 | 1 | Low | 32.82 | AAI–based | 0 | 1 |
| S6–2_chr_3749633_3764706 | 15074 | Yes | 9313 | 20 | 10 | 2 | Low | 13.73 | HMM–based | 38.22 | 1 |
| S6–2_chr_4259311_4327665 | 68355 | Yes | 49081 | 91 | 40 | 9 | Complete | 100 | Provirus | 28.2 | 1.02 |
| S7–1_chr_697377_750275 | 52899 | Yes | 48158 | 68 | 45 | 5 | High | 100 | AAI–based | 8.96 | 1.02 |
| S7–1_chr_827945_866205 | 38261 | No | NA | 47 | 33 | 2 | High | 100 | AAI–based | 0 | 1 |
| S7–1_chr_1031229_1074435 | 43207 | No | NA | 59 | 45 | 0 | High | 100 | AAI–based | 0 | 1 |
| S7–1_chr_1319039_1375137 | 56099 | No | NA | 71 | 35 | 4 | High | 100 | AAI–based | 0 | 1.02 |
| S7–1_chr_1471111_1480753 | 9643 | No | NA | 12 | 3 | 1 | Low | 16.85 | AAI–based | 0 | 1 |
| S7–1_chr_2055301_2097930 | 42630 | No | NA | 56 | 32 | 2 | High | 91.71 | AAI–based | 0 | 1 |
| S7–1_chr_2277498_2331557 | 54060 | Yes | 50157 | 74 | 48 | 6 | Complete | 100 | Provirus | 7.22 | 1 |
| S7–1_chr_2732069_2774409 | 42341 | No | NA | 55 | 40 | 0 | High | 100 | AAI–based | 0 | 1.02 |
| S7–1_pl1_166759_213278 | 46520 | Yes | 43700 | 57 | 32 | 4 | High | 93.19 | AAI–based | 6.06 | 1 |
| S7–1_pl2_2_29491 | 29490 | No | NA | 38 | 3 | 3 | Low | 32.2 | HMM–based | 0 | 1.02 |
| S7–1_pl3_7418_37997 | 30580 | No | NA | 42 | 4 | 3 | Low | 41.42 | HMM–based | 0 | 1.02 |
| S7–2_chr_265417_301903 | 36487 | No | NA | 48 | 27 | 1 | High | 100 | AAI–based | 0 | 1 |
| S7–2_chr_553976_591325 | 37350 | No | NA | 54 | 32 | 1 | High | 100 | AAI–based | 0 | 1.02 |
| S7–2_chr_1261524_1303907 | 42384 | Yes | 33779 | 57 | 4 | 4 | High | 100 | AAI–based | 20.3 | 3.06 |
| S7–2_chr_1434069_1472733 | 38665 | No | NA | 53 | 31 | 2 | High | 100 | AAI–based | 0 | 1.03 |
| S7–2_chr_1665007_1713268 | 48262 | Yes | 38310 | 66 | 37 | 9 | Complete | 100 | Provirus | 20.62 | 1 |
| S7–2_chr_2581421_2616725 | 35305 | No | NA | 52 | 30 | 0 | High | 99.94 | AAI–based | 0 | 1 |
| S7–2_chr_5197010_5244323 | 47314 | No | NA | 58 | 32 | 1 | High | 100 | AAI–based | 0 | 1 |

**Table S2 Quality assessment of predicted prophages.** Candidate prophage sequences identified by geNomad were analyzed using CheckV v1.1.1 to estimate viral genome completeness, quality and host contamination.

Candidate prophage identifiers indicate the strain, genomic replicon (chr, chromosome; pl, plasmid), and genomic coordinates of the predicted region. Sequence length corresponds to the total length of the extracted region, whereas proviral length represents the length of the viral region after exclusion of flanking host sequences identified by CheckV. Provirus status (Yes/No) indicates whether CheckV detected flanking host sequences and does not reflect the validity of the original geNomad prophage prediction. Total, viral, and host gene counts correspond to the number of predicted genes and those classified as viral or host-associated by CheckV, respectively. Genome quality is classified as complete (evidence of genome closure), high (>90% completeness), medium (50-90% completeness), or low (<50% completeness). Completeness is estimated using average amino acid identity (AAI)-based or hidden Markov model (HMM)-based approaches, or inferred from proviral boundaries. Host contamination represents the estimated percentage of the extracted sequence corresponding to host DNA. The k-mer frequency provides an indication of sequence redundancy, with values close to 1 indicating a single genome copy and elevated values suggesting potential sequence duplication. Grey shading indicates candidate prophages classified as complete by CheckV. Completeness estimates and quality classifications do not necessarily imply prophage functionality or inducibility. NA, not applicable; bp, base pairs.

**Continued on next page.**

| Candidate prophage ID (geNomad) | Sequence length (bp) | Provirus (CheckV) | Proviral length (bp) | Total genes | Viral genes | Host genes | CheckV quality | Completeness (%) | Completeness method | Host contamination (%) | k–mer frequency |
|---|---|---|---|---|---|---|---|---|---|---|---|
| S8_chr_3879132_4001633 | 122502 | Yes | 115909 | 161 | 90 | 19 | High | 100 | AAI–based | 5.38 | 1.05 |
| S8_chr_4648771_4695131 | 46361 | Yes | 41440 | 63 | 38 | 2 | Medium | 88.32 | AAI–based | 10.61 | 1 |
| S8_chr_4794397_4846544 | 52148 | Yes | 47204 | 64 | 34 | 3 | Medium | 66.52 | HMM–based | 9.48 | 1 |
| S10–1_chr_222528_275871 | 53344 | Yes | 43418 | 60 | 29 | 9 | Complete | 100 | Provirus | 18.61 | 1 |
| S10–1_chr_682145_733979 | 51835 | Yes | 49646 | 64 | 38 | 3 | High | 100 | AAI–based | 4.22 | 1 |
| S10–1_chr_4326811_4364842 | 38032 | No | NA | 49 | 31 | 2 | High | 100 | AAI–based | 0 | 1 |
| S10–2_chr_251216_288897 | 37682 | No | NA | 47 | 32 | 2 | High | 100 | AAI–based | 0 | 1 |
| S10–2_chr_457290_494602 | 37313 | No | NA | 55 | 31 | 2 | High | 100 | AAI–based | 0 | 1.01 |
| S10–2_chr_1126667_1173272 | 46606 | No | NA | 55 | 34 | 2 | High | 99.74 | AAI–based | 0 | 1 |
| S10–2_chr_1273512_1326265 | 52754 | Yes | 42860 | 74 | 44 | 7 | Complete | 100 | Provirus | 18.75 | 1 |
| S10–2_chr_2501577_2549052 | 47476 | No | NA | 59 | 33 | 2 | Medium | 72.74 | HMM–based | 0 | 1 |
| S10–2_chr_3178718_3213289 | 34572 | No | NA | 45 | 29 | 1 | High | 100 | AAI–based | 0 | 1 |
| S10–2_chr_4672713_4715876 | 43164 | No | NA | 52 | 35 | 0 | Medium | 68.3 | HMM–based | 0 | 1 |
| S10–2_chr_4979031_4996053 | 17023 | Yes | 10882 | 23 | 11 | 2 | Low | 25.72 | AAI–based | 36.07 | 1.01 |
| S11–2_chr_1396851_1444849 | 47999 | Yes | 45246 | 60 | 43 | 4 | High | 96.03 | AAI–based | 5.74 | 1 |
| S11–2_chr_1756166_1793895 | 37730 | No | NA | 48 | 34 | 1 | High | 100 | AAI–based | 0 | 1 |
| S11–2_chr_1959141_1998647 | 39507 | No | NA | 55 | 44 | 0 | High | 97.97 | AAI–based | 0 | 1 |
| S11–2_chr_2334944_2380063 | 45120 | No | NA | 52 | 35 | 2 | High | 96.39 | AAI–based | 0 | 1 |
| S11–2_chr_2577133_2630484 | 53352 | Yes | 43214 | 62 | 27 | 10 | Complete | 100 | Provirus | 19 | 1 |
| S11–2_chr_2768505_2845100 | 76596 | Yes | 74252 | 104 | 64 | 2 | High | 100 | AAI–based | 3.06 | 1 |
| S11–2_chr_3487531_3532442 | 44912 | No | NA | 61 | 45 | 1 | High | 100 | AAI–based | 0 | 1 |
| S11–3_chr_468464_482296 | 13833 | No | NA | 15 | 6 | 1 | Low | 25.49 | AAI–based | 0 | 1 |
| S11–3_chr_1312484_1357406 | 44923 | No | NA | 65 | 15 | 14 | Medium | 78.02 | HMM–based | 0 | 1 |
| S11–3_chr_2074710_2081207 | 6498 | Yes | 3432 | 10 | 5 | 2 | Low | 10.33 | AAI–based | 47.18 | 1 |
| S11–3_chr_3338604_3384650 | 46047 | Yes | 40800 | 69 | 48 | 2 | High | 100 | AAI–based | 11.39 | 1 |
| S11–4_chr_751783_767433 | 15651 | No | NA | 22 | 9 | 3 | Low | 31.8 | AAI–based | 0 | 1.05 |
| S11–4_chr_851048_860753 | 9706 | No | NA | 14 | 9 | 1 | Low | 28.42 | AAI–based | 0 | 1 |
| S11–4_chr_1261948_1311393 | 49446 | No | NA | 78 | 47 | 0 | High | 100 | AAI–based | 0 | 1 |
| S11–4_chr_1698406_1775532 | 77127 | Yes | 69764 | 113 | 61 | 9 | Complete | 100 | Provirus | 9.55 | 1 |
| S11–4_chr_2610603_2658098 | 47496 | No | NA | 72 | 50 | 1 | Medium | 75.89 | HMM–based | 0 | 1 |
| S11–4_chr_4105479_4141305 | 35827 | Yes | 31064 | 52 | 30 | 2 | Medium | 89.7 | AAI–based | 13.29 | 1 |
| S11–4_chr_4375703_4406155 | 30453 | No | NA | 38 | 29 | 1 | High | 93.66 | AAI–based | 0 | 1 |
| S11–5_chr_144235_177652 | 33418 | No | NA | 39 | 3 | 4 | High | 100 | AAI–based | 0 | 1 |
| S11–5_chr_2186980_2220951 | 33972 | No | NA | 44 | 22 | 1 | High | 100 | AAI–based | 0 | 1 |
| S11–5_chr_2476012_2491858 | 15847 | No | NA | 18 | 3 | 1 | Low | 44.61 | HMM–based | 0 | 1 |
| S11–5_chr_2720765_2771669 | 50905 | Yes | 45745 | 69 | 34 | 4 | Complete | 100 | Provirus | 10.14 | 1 |
| S11–5_chr_3529413_3578093 | 48681 | No | NA | 65 | 33 | 2 | High | 93.1 | AAI–based | 0 | 1 |
| S11–5_chr_3786475_3832575 | 46101 | No | NA | 59 | 34 | 2 | Medium | 74.03 | HMM–based | 0 | 1 |
| S11–5_chr_4062488_4098527 | 36040 | No | NA | 43 | 29 | 1 | High | 100 | AAI–based | 0 | 1 |
| S11–5_chr_4109038_4147661 | 38624 | No | NA | 52 | 29 | 2 | High | 100 | AAI–based | 0 | 1 |
| S11–5_chr_4280400_4324693 | 44294 | Yes | 42469 | 63 | 49 | 3 | High | 100 | AAI–based | 4.12 | 1 |
| S11–5_chr_4552178_4596374 | 44197 | Yes | 41498 | 53 | 38 | 3 | Medium | 88.81 | AAI–based | 6.11 | 1 |
| S13_chr_1124485_1148023 | 23539 | Yes | 11446 | 20 | 4 | 2 | High | 95.83 | AAI–based | 51.37 | 1 |
| S13_chr_1547515_1561353 | 13839 | No | NA | 19 | 5 | 0 | Low | 34.14 | AAI–based | 0 | 1 |
| S13_chr_1581047_1595962 | 14916 | No | NA | 18 | 4 | 1 | Low | 33.73 | AAI–based | 0 | 1 |
| S13_chr_1833680_1879567 | 45888 | Yes | 43003 | 59 | 39 | 3 | High | 92.2 | AAI–based | 6.29 | 1 |
| S13_chr_2218621_2272534 | 53914 | Yes | 48954 | 70 | 49 | 5 | Complete | 100 | Provirus | 9.2 | 1 |
| S13_chr_2310239_2344151 | 33913 | No | NA | 43 | 31 | 2 | High | 100 | AAI–based | 0 | 1 |
| S13_chr_2486784_2534908 | 48125 | No | NA | 63 | 40 | 2 | High | 100 | AAI–based | 0 | 1 |
| S13_chr_2549868_2588031 | 38164 | No | NA | 55 | 31 | 1 | High | 100 | AAI–based | 0 | 1.02 |
| S13_chr_2649152_2688699 | 39548 | No | NA | 54 | 36 | 0 | Medium | 86.81 | AAI–based | 0 | 1 |
| S13_chr_3039457_3091908 | 52452 | Yes | 44673 | 72 | 28 | 11 | Complete | 100 | Provirus | 14.83 | 1 |
| S13_chr_3212412_3224536 | 12125 | Yes | 10413 | 18 | 4 | 2 | Low | 24.22 | AAI–based | 14.12 | 1 |
| S13_chr_3321368_3343340 | 21973 | No | NA | 29 | 13 | 2 | Low | 45.34 | AAI–based | 0 | 1 |

**Table S2** continuation.

| Strain | Plasmid | Start (bp) | End (bp) | Strand | Reference accession | Bacteriocin/ immunity gene | Identity (%) | Query coverage (%) | Alignment length (aa) | Query length (aa) | Hit length (aa) | E−value | Bit score |
|---|---|---|---|---|---|---|---|---|---|---|---|---|---|
| S2 | pl1 | 75797 | 76144 | − | WP_000762570.1 | ColIb Immunity | 90.44 | 100 | 115 | 115 | 115 | 2.01e−73 | 211 |
| S3 | pl1 | 45979 | 46314 | + | WP_001080729.1 | ColIa Immunity | 99.1 | 100 | 111 | 111 | 111 | 5.08e−79 | 224 |
| S3 | pl2 | 56342 | 56689 | + | WP_000762570.1 | ColIb Immunity | 90.44 | 100 | 115 | 115 | 115 | 2.09e−73 | 211 |
| S3 | pl4 | 589 | 930 | + | WP_000058760.1 | ColE1 Immunity | 99.11 | 100 | 113 | 113 | 113 | 1.85e−76 | 218 |
| S3 | pl4 | 927 | 2495 | − | P02978.1 | ColE1 | 99.81 | 100 | 522 | 522 | 522 | 0.00e+00 | 1049 |
| S4 | pl1 | 61460 | 61795 | + | WP_001080729.1 | ColIa Immunity | 98.2 | 100 | 111 | 111 | 111 | 2.23e−78 | 223 |
| S5 | pl1 | 110612 | 111799 | + | WP_001582575.1 | ColIa | 99.49 | 63 | 395 | 626 | 395 | 0.00e+00 | 805 |
| S5 | pl1 | 110612 | 111799 | + | P04479 | ColIb | 99.24 | 63 | 395 | 626 | 395 | 0.00e+00 | 803 |
| S5 | pl1 | 111866 | 112492 | + | WP_001582575.1 | ColIa | 98.08 | 33 | 208 | 626 | 208 | 3.09e−142 | 409 |
| S5 | pl1 | 112514 | 112849 | − | WP_001080729.1 | ColIa Immunity | 100 | 100 | 111 | 111 | 111 | 2.91e−79 | 225 |
| S7−1 | pl1 | 24258 | 24593 | + | WP_001080729.1 | ColIa Immunity | 98.2 | 100 | 111 | 111 | 111 | 2.35e−78 | 223 |
| S7−1 | pl1 | 24615 | 26495 | − | WP_001582575.1 | ColIa | 99.2 | 100 | 626 | 626 | 626 | 0.00e+00 | 1261 |
| S7−1 | pl2 | 7418 | 7753 | − | WP_001080729.1 | ColIa Immunity | 99.06 | 96 | 107 | 111 | 111 | 3.08e−76 | 218 |
| S7−1 | pl3 | 51853 | 52200 | + | WP_000762570.1 | ColIb Immunity | 90.44 | 100 | 115 | 115 | 115 | 2.16e−73 | 211 |
| S7−1 | pl9 | 2509 | 4074 | + | P02978.1 | ColE1 | 86.97 | 100 | 522 | 522 | 521 | 0.00e+00 | 837 |
| S7−1 | pl9 | 4071 | 4412 | − | WP_000058760.1 | ColE1 Immunity | 92.92 | 100 | 113 | 113 | 113 | 8.17e−62 | 181 |
| S10−2 | pl1 | 107830 | 109710 | + | WP_001582575.1 | ColIa | 98.88 | 100 | 626 | 626 | 626 | 0.00e+00 | 1253 |
| S10−2 | pl1 | 109732 | 110067 | − | WP_001080729.1 | ColIa Immunity | 100 | 100 | 111 | 111 | 111 | 3.00e−79 | 225 |
| S11−5 | pl3 | 1848 | 2372 | + | CAA30020.1 | ColN Immunity | 87.83 | 88 | 115 | 131 | 174 | 7.18e−64 | 189 |
| S11−5 | pl3 | 2381 | 3544 | − | CAA68592.1 | ColN | 100 | 100 | 387 | 387 | 387 | 0.00e+00 | 773 |
| S13 | pl1 | 22704 | 23039 | + | WP_001080729.1 | ColIa Immunity | 98.2 | 100 | 111 | 111 | 111 | 2.34e−78 | 223 |

**Table S3 Identification of putative colicin and cognate immunity genes**. Colicin and immunity genes were identified by BLASTp comparison against reference protein sequences. Plasmid identifiers (pl1, pl2, etc.) are strain-specific. Darker grey shading indicates colicin-encoding genes visualised in Fig. 4 and Fig. S11, whereas lighter grey shading indicates partial sequences of colicin-encoding genes (i.e. hits with query coverage below 80%). In strain S5, two adjacent coding sequences on pl1 aligned to the ColIa reference protein with query coverages of 63% and 33%, respectively, suggesting an interrupted colicin Ia gene. The first fragment also matched the ColIb reference protein sequence, reflecting the high amino acid sequence similarity between the N-terminal regions of colicins Ia and Ib. Several strains harboured putative orphan immunity genes (i.e. immunity genes for which no corresponding colicin gene was detected in the same strain [33]).

| Strain | Replicon | Start (bp) | End (bp) | Strand | Reference accession | Microcin | Protein length (aa) | Identity (%) | BLASTp E–value | BLASTp bit score | HMM E–value | HMM bit score |
|---|---|---|---|---|---|---|---|---|---|---|---|---|
| S2 | pl1 | 5955 | 6317 | – | I6ZU90 | MccPDI | 120 | 97.5 | 2.84e–82 | 229 | 1.6e–22 | 82.1 |
| S5 | pl1 | 116589 | 116900 | + | P22522 | MccV | 103 | 100 | 1.36e–74 | 208 | 2.7e–21 | 78.1 |
| S7–1 | chr | 4620012 | 4620248 | – | Q712Q0 | MccI47 | 78 | 91.23 | 9.62e–37 | 110 | 4.1e–07 | 32.8 |
| S7–1 | chr | 4622525 | 4622752 | + | P62530 | MccH47 | 75 | 100 | 8.21e–45 | 130 | 4.2e–13 | 52 |
| S7–1 | chr | 4628635 | 4629015 | – | EN33 | MccEN33 | 126 | 100 | 7.12e–72 | 202 | 7.3e–15 | 57.6 |
| S7–1 | pl10 | 3914 | 4213 | – | Q9Z4N4 | MccE492 | 99 | 80.44 | 4.09e–42 | 125 | 7.2e–19 | 70.5 |
| S7–2 | chr | 1864425 | 1864757 | – | Q83TS1 | MccM | 110 | 97.83 | 2.69e–60 | 172 | 9.8e–14 | 54 |
| S7–2 | chr | 1870770 | 1871063 | – | P62530 | MccH47 | 97 | 100 | 8.97e–45 | 131 | 9.1e–13 | 50.9 |
| S7–2 | chr | 1872486 | 1872719 | + | Q712Q0 | MccI47 | 77 | 96.49 | 4.36e–39 | 116 | 1.8e–08 | 37.1 |
| S7–2 | chr | 3304112 | 3304492 | + | EN33 | MccEN33 | 126 | 100 | 7.12e–72 | 202 | 6.9e–15 | 57.6 |
| S7–2 | chr | 3310375 | 3310602 | – | P62530 | MccH47 | 75 | 100 | 8.21e–45 | 130 | 4.0e–13 | 52 |
| S7–2 | chr | 3312103 | 3312339 | + | Q712Q0 | MccI47 | 78 | 91.23 | 9.62e–37 | 110 | 3.9e–07 | 32.8 |
| S7–2 | chr | 4784594 | 4784974 | – | EN33 | MccEN33 | 126 | 99.06 | 2.93e–71 | 201 | 1.3e–14 | 56.8 |
| S8 | chr | 3733034 | 3733327 | + | P62530 | MccH47 | 97 | 100 | 1.21e–44 | 131 | 8.7e–13 | 50.9 |
| S8 | chr | 3739343 | 3739675 | + | Q83TS1 | MccM | 110 | 100 | 3.12e–62 | 177 | 5.5e–14 | 54.7 |
| S10–2 | pl1 | 129895 | 130206 | + | P22522 | MccV | 103 | 100 | 1.36e–74 | 208 | 2.8e–21 | 78.1 |

**Table S4 Identification of putative microcin genes.** Microcin-encoding genes identified with MicSearch [23,34], which employs hidden Markov model (HMM)-based screening followed by BLASTp comparison against reference protein sequences. Reference accessions correspond to UniProtKB entries, except for MccEN33, for which the original reference identifier is retained. Chromosomal and plasmid locations are indicated by chr and strain-specific plasmid identifiers (pl1, pl2, etc.), respectively. Genomic coordinates are reported relative to the original replicon sequences, with negative-strand coordinates converted from the reverse-complement coordinate system used by MicSearch. Coloured shading indicates chromosomally encoded microcins, following the colour scheme used in Fig. S16, whereas unshaded rows indicate plasmid-encoded microcins. Multiple copies of genes encoding MccH47, MccI47 and MccEN33 were detected in strain S7-2 (Fig. S16). The MccEN33 reference sequence used by MicSearch, obtained from the pblast_database provided in [34], corresponds to the EcWA sequence in EcLR134092_2, included in the supplementary files of [22]:
MRNITTDELALIHGAGLDKDASVAIGTAAGGFLGKATKIPGADIAGSAIGGYIGGVIADGSNRTITIPSNGINYNPGIGLGSFNPNYNGGLLNSGFNSSTSSSSSGS. Of the two MccEN33 copies detected in strain S7-2, one exhibited 100% amino acid sequence identity to the reference, whereas the other exhibited 99.06% identity due to a single nucleotide substitution resulting in an asparagine-to-histidine substitution at position 3 (N3H).

| Query plasmid | Subject plasmid | Query length (bp) | Subject length (bp) | Query coverage | Subject coverage | Mean identity (%) | Similarity category |
| --- | --- | --- | --- | --- | --- | --- | --- |
| S10−2_pl6 | S3_pl8 | 4072 | 4072 | 100.00 | 100.00 | 100.00 | near−identical plasmid |
| S3_pl3 | S7−1_pl5 | 7939 | 7939 | 100.00 | 100.00 | 100.00 | near−identical plasmid |
| S10−2_pl4 | S7−1_pl5 | 7939 | 7939 | 100.00 | 100.00 | 99.96 | near−identical plasmid |
| S10−2_pl4 | S3_pl3 | 7939 | 7939 | 100.00 | 100.00 | 99.96 | near−identical plasmid |
| S10−2_pl5 | S3_pl7 | 5163 | 5164 | 100.00 | 100.00 | 99.90 | near−identical plasmid |
| S7−1_pl7 | S8_pl2 | 5631 | 5631 | 100.00 | 100.00 | 99.88 | near−identical plasmid |
| S13_pl9 | S4_pl4 | 2077 | 2113 | 100.00 | 99.48 | 99.71 | near−identical plasmid |
| S7−1_pl3 | S3_pl2 | 68300 | 93556 | 96.20 | 72.68 | 99.59 | extensive backbone similarity |
| S13_pl4 | S8_pl2 | 5631 | 5631 | 100.00 | 100.00 | 99.49 | near−identical plasmid |
| S13_pl4 | S7−1_pl7 | 5631 | 5631 | 100.00 | 100.00 | 99.45 | near−identical plasmid |
| S3_pl7 | S7−1_pl8 | 5164 | 5164 | 100.00 | 100.00 | 99.38 | near−identical plasmid |
| S10−2_pl5 | S7−1_pl8 | 5163 | 5164 | 100.00 | 100.00 | 99.28 | near−identical plasmid |
| S10−2_pl5 | S13_pl6 | 5163 | 5165 | 100.00 | 100.00 | 99.19 | near−identical plasmid |
| S13_pl6 | S3_pl7 | 5165 | 5164 | 100.00 | 100.00 | 99.17 | near−identical plasmid |
| S13_pl6 | S4_pl2 | 5165 | 5166 | 100.00 | 100.00 | 99.17 | near−identical plasmid |
| S13_pl3 | S3_pl3 | 7939 | 7939 | 100.00 | 100.00 | 99.13 | near−identical plasmid |
| S13_pl3 | S7−1_pl5 | 7939 | 7939 | 100.00 | 100.00 | 99.13 | near−identical plasmid |
| S10−2_pl4 | S13_pl3 | 7939 | 7939 | 100.00 | 100.00 | 99.12 | near−identical plasmid |
| S4_pl1 | S13_pl1 | 94611 | 75541 | 45.71 | 52.98 | 99.11 | partial sequence similarity |
| S3_pl5 | S8_pl2 | 5874 | 5631 | 94.94 | 99.04 | 99.10 | near−identical plasmid |
| S3_pl5 | S7−1_pl7 | 5874 | 5631 | 94.96 | 99.06 | 99.07 | near−identical plasmid |
| S13_pl6 | S7−1_pl8 | 5165 | 5164 | 100.00 | 100.00 | 98.82 | near−identical plasmid |
| S3_pl5 | S13_pl4 | 5874 | 5631 | 94.96 | 99.06 | 98.82 | near−identical plasmid |
| S3_pl7 | S4_pl2 | 5164 | 5166 | 100.00 | 100.00 | 98.47 | near−identical plasmid |
| S10−2_pl5 | S4_pl2 | 5163 | 5166 | 100.00 | 100.00 | 98.47 | near−identical plasmid |
| S10−2_pl2 | S7−1_pl1 | 83414 | 81679 | 93.93 | 95.48 | 98.38 | near−identical plasmid |
| S4_pl1 | S3_pl2 | 94611 | 93556 | 36.52 | 38.25 | 98.33 | partial sequence similarity |
| S4_pl2 | S7−1_pl8 | 5166 | 5164 | 100.00 | 100.00 | 98.22 | near−identical plasmid |
| S4_pl1 | S7−1_pl3 | 94611 | 68300 | 30.56 | 42.21 | 98.15 | partial sequence similarity |
| S7−1_pl3 | S13_pl1 | 68300 | 75541 | 55.47 | 44.58 | 98.09 | partial sequence similarity |
| S13_pl1 | S3_pl2 | 75541 | 93556 | 64.37 | 56.03 | 97.97 | extensive backbone similarity |
| S3_pl1 | S7−1_pl2 | 97067 | 80190 | 76.67 | 91.52 | 97.87 | extensive backbone similarity |
| S3_pl2 | S8_pl1 | 93556 | 71085 | 17.85 | 18.02 | 97.79 | partial sequence similarity |
| S13_pl2 | S7−1_pl2 | 66612 | 80190 | 82.49 | 67.81 | 97.74 | extensive backbone similarity |
| S3_pl2 | S7−1_pl2 | 93556 | 80190 | 21.20 | 21.64 | 97.61 | partial sequence similarity |
| S3_pl1 | S4_pl1 | 97067 | 94611 | 23.26 | 25.27 | 97.46 | partial sequence similarity |
| S7−1_pl3 | S7−1_pl2 | 68300 | 80190 | 22.73 | 16.23 | 97.44 | partial sequence similarity |
| S7−1_pl4 | S11−5_pl2 | 23377 | 42578 | 52.79 | 29.83 | 97.43 | partial sequence similarity |
| S11−4_pl1 | S4_pl1 | 126112 | 94611 | 14.93 | 13.04 | 97.14 | partial sequence similarity |
| S2_pl1 | S3_pl2 | 109170 | 93556 | 11.17 | 17.22 | 97.09 | partial sequence similarity |
| S2_pl1 | S7−1_pl3 | 109170 | 68300 | 10.87 | 23.11 | 97.06 | partial sequence similarity |
| S10−2_pl1 | S5_pl1 | 142365 | 144450 | 64.13 | 63.42 | 97.06 | extensive backbone similarity |
| S3_pl2 | S3_pl1 | 93556 | 97067 | 15.82 | 15.39 | 97.04 | partial sequence similarity |
| S3_pl2 | S13_pl2 | 93556 | 66612 | 12.26 | 17.27 | 97.03 | partial sequence similarity |
| S11−3_pl1 | S11−4_pl1 | 143975 | 126112 | 17.91 | 28.70 | 97.02 | partial sequence similarity |
| S13_pl2 | S8_pl1 | 66612 | 71085 | 84.81 | 79.75 | 96.68 | extensive backbone similarity |
| S8_pl1 | S7−1_pl3 | 71085 | 68300 | 11.24 | 17.46 | 96.67 | partial sequence similarity |
| S3_pl1 | S8_pl1 | 97067 | 71085 | 58.01 | 80.07 | 96.63 | extensive backbone similarity |
| S7−1_pl2 | S8_pl1 | 80190 | 71085 | 71.59 | 79.79 | 96.60 | extensive backbone similarity |
| S11−3_pl1 | S4_pl1 | 143975 | 94611 | 13.55 | 22.67 | 96.59 | partial sequence similarity |

**Table S5 Sequence similarity among plasmids identified across assemblies.** Pairwise comparisons of plasmid sequences showing different degrees of nucleotide sequence similarity. Plasmid pairs were classified as near-identical (≥98% nucleotide identity across ≥90% of both plasmid lengths), showing extensive backbone similarity (≥95% identity across ≥50% of both plasmid lengths), or showing partial sequence similarity (≥95% identity across

≥10% of both plasmid lengths). Query and subject lengths are expressed in base pairs (bp), and coverage represents the proportion of each plasmid aligned. Colors correspond to the plasmid groups shown in Fig. S13. Sets of plasmids shared by multiple strains are represented by all unique pairwise comparisons (e.g., 1, 6, and 10 comparisons for sets shared by 2, 4, and 5 strains, respectively).

**Continued below:**

| Query plasmid | Subject plasmid | Query length (bp) | Subject length (bp) | Query coverage | Subject coverage | Mean identity (%) | Similarity category |
| --- | --- | --- | --- | --- | --- | --- | --- |
| S11−4_pl1 | S7−1_pl3 | 126112 | 68300 | 14.41 | 10.08 | 96.56 | partial sequence similarity |
| S11−5_pl1 | S11−2_pl1 | 106597 | 58647 | 43.36 | 74.13 | 96.31 | partial sequence similarity |
| S13_pl1 | S13_pl2 | 75541 | 66612 | 31.86 | 36.20 | 96.29 | partial sequence similarity |
| S7−1_pl3 | S3_pl1 | 68300 | 97067 | 14.67 | 10.44 | 96.22 | partial sequence similarity |
| S13_pl4 | S13_pl5 | 5631 | 5210 | 41.75 | 45.05 | 96.13 | partial sequence similarity |
| S10−2_pl1 | S3_pl2 | 142365 | 93556 | 13.62 | 24.83 | 96.13 | partial sequence similarity |
| S13_pl2 | S3_pl1 | 66612 | 97067 | 81.48 | 55.37 | 96.09 | extensive backbone similarity |
| S11−5_pl1 | S5_pl1 | 106597 | 144450 | 51.53 | 37.41 | 95.86 | partial sequence similarity |
| S7−1_pl2 | S13_pl1 | 80190 | 75541 | 38.27 | 40.77 | 95.76 | partial sequence similarity |
| S13_pl1 | S3_pl1 | 75541 | 97067 | 36.14 | 29.16 | 95.67 | partial sequence similarity |
| S10−2_pl1 | S11−5_pl1 | 142365 | 106597 | 36.39 | 47.73 | 95.41 | partial sequence similarity |
| S11−2_pl1 | S5_pl1 | 58647 | 144450 | 34.53 | 14.37 | 95.39 | partial sequence similarity |
| S11−5_pl1 | S4_pl1 | 106597 | 94611 | 12.95 | 14.58 | 95.35 | partial sequence similarity |
| S7−1_pl1 | S2_pl1 | 81679 | 109170 | 83.14 | 62.70 | 95.34 | extensive backbone similarity |
| S3_pl5 | S7−1_pl10 | 5874 | 4404 | 51.74 | 68.85 | 95.33 | extensive backbone similarity |
| S11−5_pl1 | S3_pl2 | 106597 | 93556 | 16.45 | 18.60 | 95.32 | partial sequence similarity |
| S11−4_pl3 | S11−3_pl3 | 2291 | 4779 | 31.38 | 15.04 | 95.29 | partial sequence similarity |
| S4_pl1 | S2_pl1 | 94611 | 109170 | 15.30 | 12.01 | 95.25 | partial sequence similarity |
| S8_pl1 | S13_pl1 | 71085 | 75541 | 37.00 | 36.25 | 95.23 | partial sequence similarity |
| S10−2_pl1 | S11−3_pl1 | 142365 | 143975 | 35.41 | 35.58 | 95.20 | partial sequence similarity |
| S7−1_pl10 | S13_pl4 | 4404 | 5631 | 62.13 | 48.73 | 95.09 | partial sequence similarity |
| S7−1_pl10 | S8_pl2 | 4404 | 5631 | 62.13 | 48.73 | 95.09 | partial sequence similarity |
| S7−1_pl10 | S7−1_pl7 | 4404 | 5631 | 62.13 | 48.71 | 95.09 | partial sequence similarity |
| S7−1_pl10 | S7−1_pl5 | 4404 | 7939 | 72.25 | 40.17 | 95.02 | partial sequence similarity |

**Table S5** continuation.

| Shared region ID | Strain | Replicon | Start (bp) | End (bp) | Region length (bp) | Panaroo genes (n) | Loci (n) | Panaroo gene IDs | Protein annotations |
|---|---|---|---|---|---|---|---|---|---|
| S6_R1 | S6−1<br>S6−2 | Chromosome<br>Chromosome | 4153435<br>3145521 | 4156216<br>3148302 | 2782<br>2782 | 3<br>3 | 3<br>3 | group_1078; group_1448; ydhP | Gamma−glutamylcyclotransferase; Inner membrane transport protein YdhP; Transcriptional regulator |
| S7_R1 | S7−1<br>S7−2 | Chromosome<br>Chromosome | 4617187<br>3276197 | 4655895<br>3315164 | 38709<br>38968 | 14<br>13 | 14<br>13 | group_1284; group_1629; group_210; group_2585; group_3451; group_4852; group_4909; group_499; group_5042; group_627; group_679; group_912; intB (S7−1); mchS2 | Cytosolic 5'−nucleotidase 1A; DNA−binding protein; Esterase family protein; Glucosyl−transferase; hypothetical protein; MchS2 protein; Outer membrane transporter CdiB; phosphorothioated DNA−binding restriction endonuclease; Putative protein IntB (S7−1); restriction endonuclease subunit S; Unassigned protein (S7−2) |
| S11_R1 | S11−2<br>S11−5<br>S11−5 | Chromosome<br>Chromosome<br>Chromosome | 2336935<br>3558796<br>3811543 | 2355296<br>3576102<br>3813613 | 18362<br>17307<br>2071 | 7<br>3<br>4 | 7<br>3<br>4 | group_1858; group_2379; group_2810; group_2907; group_4590; group_5031; recT | AraC family transcriptional regulator; Bor family protein; DUF1398 domain−containing protein; Glycoside hydrolase family 108 protein; Holin; Phage holin family protein; Recombinase RecT |
| S11_R2 | S11−2<br>S11−5 | Chromosome<br>Chromosome | 2377414<br>3529413 | 2380063<br>3532074 | 2650<br>2662 | 3<br>3 | 3<br>3 | group_5460; group_5873; group_5979 | DUF4376 domain−containing protein; hypothetical protein; YadA−like family protein |
| S11_R3 | S11−2<br>S11−5 | Chromosome<br>Chromosome | 3518394<br>4316016 | 3526355<br>4321744 | 7962<br>5729 | 5<br>6 | 5<br>6 | group_2972; group_366 (S11−2); group_4582 (S11−5); group_4583; group_4584; group_5658; group_6212 (S11−5) | DNA 5'−3' helicase (S11−2); DUF7446 domain−containing protein (S11−5); Hypervirulence associated protein TUDOR domain−containing protein; Phage protein (S11−5); recombinase; Recombinase; Single−stranded DNA−binding protein |
| S11_R4 | S11−2<br>S11−5 | pl1<br>pl1 | 2424<br>13210 | 44522<br>36011 | 42099<br>22802 | 18<br>17 | 18<br>17 | group_3540 (S11−2); group_3642; group_4316; group_4319; group_5396; ompP; yuaB; yuaC; yuaD; yuaE; yuaF; yuaH; yuaM; yuaN; yuaO; yuaP; yuaQ; yuaR | Autotransporter outer membrane beta−barrel domain−containing protein (S11−5); hypothetical protein; IS3 family IS3 transposase ORF A; IS3 family ISEc17 transposase ORF B; omptin family outer membrane protease OmpP; Putative hydrolase YuaR; Putative transposase (S11−2); Transposase; Uncharacterized HTH−type transcriptional regulator YuaB; Uncharacterized membrane protein YuaD; Uncharacterized membrane protein YuaF; Uncharacterized membrane protein YuaP; Uncharacterized protein YuaC; Uncharacterized protein YuaE; Uncharacterized protein YuaH (S11−5); Uncharacterized protein YuaM; Uncharacterized protein YuaN; Uncharacterized protein YuaO (S11−2); Uncharacterized protein YuaQ |
| S11_R5 | S11−3<br>S11−4 | Chromosome<br>Chromosome | 867431<br>2189535 | 872925<br>2197601 | 5495<br>8067 | 4<br>4 | 5<br>4 | group_1848; group_3623; group_4895; group_5428 | DNA−binding protein (S11−4); hypothetical protein; Integrase catalytic domain−containing protein (S11−3); RHS element core protein; Sel1 repeat family protein; YD repeat−containing protein (S11−3) |
| S11_R6 | S11−3<br>S11−4 | Chromosome<br>Chromosome | 2702958<br>3819054 | 2725867<br>3843263 | 22910<br>24210 | 18<br>18 | 18<br>18 | group_4631; group_4632; group_4633; group_4634; group_4635; group_4636; group_4637; group_4638; group_4639; group_4640; group_5100; group_5665; group_5666; group_5667; group_5668; group_5926; group_6007; group_6244 | Ag(+)−translocating P−type ATPase SilP; copper resistance inner membrane protein PcoD; copper resistance membrane spanning protein PcoS; copper resistance system metallochaperone PcoC; copper resistance system metallochaperone PcoE (S11−4); copper response regulator transcription factor PcoR; Copper−binding protein (S11−3); copper−binding protein PcoB; copper/silver response regulator transcription factor SilR; copper/silver sensor histidine kinase SilS; Cu(+)/Ag(+) efflux RND transporter outer membrane channel SilC; Cu(+)/Ag(+) efflux RND transporter periplasmic adaptor subunit SilB; Cu(+)/Ag(+) efflux RND transporter periplasmic metallochaperone SilF; Cu(+)/Ag(+) efflux RND transporter permease subunit SilA; DUF2933 domain−containing protein; DUF305 domain−containing protein; DUF411 domain−containing protein (S11−3); hypothetical protein (S11−4); multicopper oxidase PcoA; silver−binding protein SilE |
| S11_R7 | S11−3<br>S11−4 | pl1<br>pl1 | 90739<br>70100 | 111325<br>103996 | 20587<br>33897 | 4<br>4 | 4<br>4 | group_3064 (S11−3); group_4547; group_4598 (S11−4); group_4607; group_4675 (S11−3); group_5673 (S11−4) | Antitoxin ParD (S11−3); InsB; IS1 family transposase; IS5 family IS5 transposase (S11−3); Phospholipase (S11−4) |

**Table S6 Sympatric pair-specific genomic regions and associated gene content.** Pairwise comparison of all sixteen strains (120 possible strain pairs, of which nine are sympatric) identified 104 shared pair-specific genomic regions across 45 strain pairs. Of these, nine genomic regions were identified in four sympatric strain pairs and are presented here, together with their strain-specific genomic coordinates, region lengths, and numbers of Panaroo gene clusters and loci. Pair-specific genes were defined as genes present in both strains of a given pair and absent from all other strains. Local genomic clusters contained at least three pair-specific Panaroo genes, with a maximum distance of 20 kb between neighbouring relevant genes. Entries shown in dark grey were assigned to the corresponding genomic region in only one of the two strains, indicated in parentheses. Such differences may reflect variation in genomic organization, annotation, or coordinate availability rather than actual gene absence. Grey background shading highlights the two genomic regions discussed in the main text, namely S11_R6, the 18-gene copper- and silver-resistance system, and S7_R1, the 13-gene pair-specific cluster embedded within a larger genomic island containing multiple antagonism-related determinants (Fig. S15).

24. Seemann T. *Abricate*. n.d. https://github.com/tseemann/abricate.

25. Le K. *Curated Virulence Factors for E. Coli*. n.d. https://github.com/phac35 nml/ecoli_vf.

34. Feller AL. *Cinful_v2*. n.d. https://github.com/AaronFeller/Cinful_v2.
